# Causal inference from noisy partial observations of linear stochastic systems via observable subspace inclusion

**DOI:** 10.64898/2026.11.26.769606

**Authors:** Daiki Sekizawa, Masafumi Oizumi

## Abstract

Causal inference from neural time series is confounded by correlations induced by hidden common inputs, a problem especially acute in neuroscience because the full set of variables shaping neural activity is rarely accessible. Prediction-based methods such as Granger causality can therefore falsely attribute such dependencies to causal influence. In contrast, delay coordinate reconstruction, closely connected to observability in control theory, offers an alternative approach. The basic principle is that, in deterministic systems, downstream delays can reconstruct upstream state, but not generally vice versa. This asymmetry in reconstructability provides a signature of causality and underlies causal inference based on Takens’ theorem. In stochastic dynamics, however, dynamical and observation noise prevent exact reconstruction even when a causal path exists. Here, we extend observability-based causal inference to partially observed linear stochastic systems. To prepare for this extension, we develop a regression-based criterion for causal pathways in deterministic linear systems, building on the relation between causality and observable subspace inclusion. We then use the Koopman operator to characterize the dynamical information accessible from each observation and relate observability to Koopman eigenvalue inclusion. Combining these deterministic results with techniques that remove direct contributions of dynamical and observation noise from covariance-based estimates, we derive two criteria for stochastic time series: time-lagged covariance regression and stochastic Koopman eigenvalue inclusion. In simulations modeling partially observed noisy neural circuits, both criteria identified a causal pathway to a brain region associated with behavioral output and rejected spurious causal relationships induced by an unobserved common input. Our findings provide a theoretical basis for investigating the causal organization of neural circuits from incomplete recordings, with broader implications for causal inference in neuroscience and beyond.

---

Correlations induced by hidden common inputs can confound causal inference from neural time series even in the absence of a causal relation, a problem that is particularly serious because the full set of variables shaping neural activity is rarely accessible (Fig. 1A) [1–3]. Granger causality, for example, identifies directed predictive relationships by asking whether the past of one variable improves prediction of another [4, 5]. When a relevant common input is unobserved, information about that input can be shared across recorded variables and produce false-positive causal detection [6]. Although intervention-based methods can help distinguish causal influence from such confounding [7–9], they are often unavailable or impractical. Causal inference from partially observed time series therefore requires criteria that distinguish dependencies generated by hidden common inputs from those associated with causal pathways [10–13].

**Figure 1.**
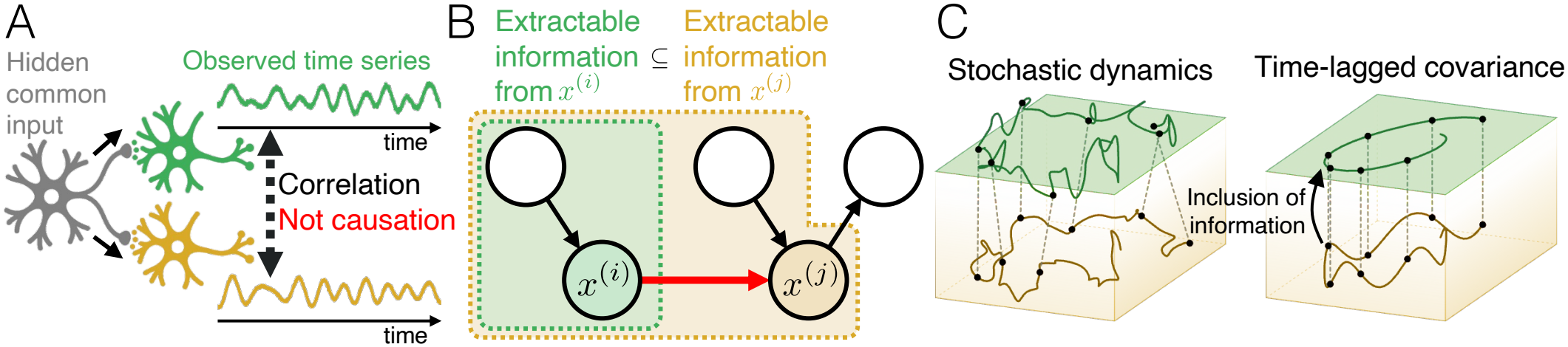
Inferring causal interactions through observability. (**A**) A hidden common input can induce correlation between two observed time series even when neither variable causally influences the other. (**B**) When a directed causal path *i* ⇝ *j* exists, the information extractable from the upstream observation *x*^(*i*)^ is generically included in that extractable from the downstream observation *x*^(*j*)^, but not vice versa. (**C**) In stochastic dynamics, dynamical and observation noise prevent exact reconstruction of upstream trajectories from downstream delay coordinates. Time-lagged covariance allows us to test the inclusion of information without requiring exact trajectory reconstruction.

To address this challenge, state-space modeling [14, 15] is widely used to infer neural interactions from partially observed recordings, but causal pathways inferred from these models can be spurious [16, 17]. These state-space modeling approaches include dynamic causal modeling (DCM), a widely used method for inferring effective connectivity in neuroscience [18]. These state-space approaches infer dynamical models that include hidden states from observed time series and use the estimated model parameters to assess dynamical connections. However, even when a model reproduces the observed dynamics exactly, different choices of hidden-state coordinates can yield the same observation likelihood while changing the inference of connections represented by the state transition matrix [17]. Consequently, a state-space model can reproduce the observed dynamics while yielding spurious causal pathways [16, 17].

Delay coordinate reconstruction, which is closely connected to observability in control theory, provides another route for causal inference without identifying a full state-space model. Takens’ embedding theorem establishes that, under appropriate conditions, the state of a deterministic dynamical system can be reconstructed from delays of a partial observation [19, 20]. When one variable causally influences another, delays of the downstream variable can generically contain sufficient information to reconstruct the upstream variable, whereas the reverse does not generally hold. Methods such as convergent cross mapping (CCM) exploit this asymmetry in reconstructability to infer causal direction [21]. For deterministic linear systems, the same relation can be stated in terms of observability [22, 23].

However, because neural recordings are stochastic, it remains challenging to apply these reconstruction-based methods, which assume deterministic systems, to such recordings. Neural activity exhibits stochastic fluctuations, and recordings are also subject to observation noise [24, 25]. A fundamental difficulty is that dynamical and observation noise generally prevent exact state reconstruction from delay coordinates. Indeed, previous numerical studies have reported that CCM, which relies on exact state reconstruction, can produce unreliable causal inference in stochastic systems [26–28]. These findings raise the question of how causal pathways can be distinguished from dependencies induced by hidden common inputs in stochastic recordings. Given these fundamental challenges, it is essential to extend reconstruction-based causal inference to stochastic dynamics and make it broadly applicable to stochastic systems including neural systems.

Here, we establish observability-based criteria for causal inference in partially observed linear stochastic systems. In preparation for the extension to stochastic systems, we first formulate the reconstruction asymmetry in deterministic linear systems as observable subspace inclusion. Combining this formulation with techniques that remove direct contributions of dynamical and observation noise [29], we derive two criteria: time-lagged covariance regression and stochastic Koopman eigenvalue inclusion. We show in simulations modeling partially observed neural circuits that both criteria identified a causal pathway to a brain region associated with behavioral output and rejected spurious causal relationships induced by an unobserved common input, whereas Granger causality, CCM, and state-space modeling approaches gave ambiguous or misleading indications of causality.

## GENERAL STRATEGY

To distinguish causal pathways from dependence induced by hidden common inputs, we formulate causal inference by comparing the information about latent dynamics that can be extracted from different observed time series (Fig. 1B). If *i* causally influences *j*, the downstream variable *j* receives information from the upstream variable *i*, whereas *i* does not generally receive information originating from *j* unless a reverse causal path also exists. Consequently, the upstream variable is generically observable from the delay coordinates of the downstream variable, whereas the converse does not generally hold. In Fig. 1B, the green and gold outlined regions represent the information extractable from *x*^(*i*)^ and *x*^(*j*)^, respectively. The gold region contains the green region and may include additional information arising from *j*’s own dynamics or other inputs. Thus, a causal pathway generically gives rise to inclusion of the information extractable from the upstream observation in that from the downstream observation, which we formulate as observable subspace inclusion in linear systems.

Based on this information asymmetry, our strategy for causal inference is as follows: first, characterize the maximally accessible dynamical information from each observed time series; then, ask whether all of the information accessible from one time series is fully contained in the information accessible from the other. It is essential to distinguish whether only some or all of the information is shared, because a common input can produce shared information without a causal path.

To apply this strategy to stochastic dynamics, we need to test the inclusion of accessible dynamical information without relying on exact trajectory reconstruction, which dynamical and observation noise generally prevent (Fig. 1C, left). For linear stochastic systems, the observability relation between upstream and downstream variables remains valid despite this limitation. As illustrated in Fig. 1C (right), time-lagged covariance matrices remove the direct contributions of noise uncorrelated with earlier observations while retaining the observability relation, allowing us to test the inclusion of extractable information through linear regression. To provide further insight into causal relationships in a more interpretable way, we also introduce the Koopman operator to characterize the accessible dynamics mode by mode and derive a complementary criterion based on eigenvalue inclusion. We demonstrate the effectiveness of both criteria in numerical simulations of partially observed neural circuits.

## BACKGROUND: CAUSAL PATHWAYS AND OBSERVABILITY

The established correspondence between causal pathways and observability in deterministic linear systems [22, 30] provides the basis for our regression-based test and its extension to stochastic dynamics, under generic conditions. We first review this relation in terms of the linear functionals of the latent state accessible from each observation. We then introduce a regression-based test of the observability relation using recorded trajectories and clarify how insufficient state information can lead to misleading reconstruction.

### Established observability criterion for causal pathways

To formulate the established observability criterion for causal pathways, we first characterize the linear functionals of the latent state extractable from delay coordinates (Fig. 2A). Consider a discrete time linear dynamical system

**Figure 2.**
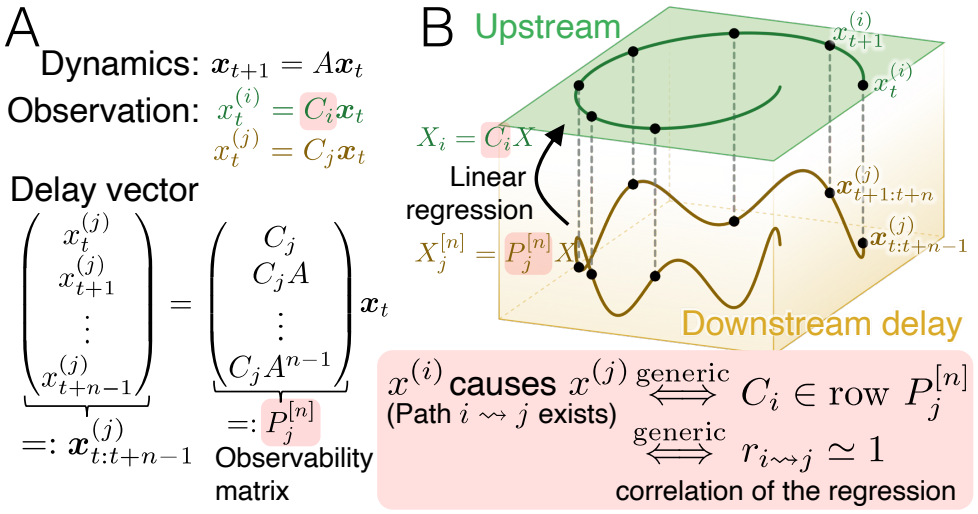
Causal inference through observability in deterministic linear systems. (**A**) The dynamics and observations are given by ***x***_*t*+1_ = *A****x***_*t*_ and 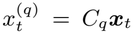, respectively. The downstream delay vector satisfies 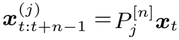, where 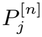 is the observability matrix formed by stacking *C*_*j*_, *C*_*j*_ *A*, …, *C*_*j*_ *A*^*n−*1^. (**B**) Upstream observations and downstream delay vectors satisfy *X*_*i*_ = *C*_*i*_*X* and 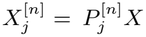, respectively, where *X* is the latent trajectory matrix. When *X* has full rank, exact linear regression of *X*_*i*_ on 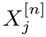 identifies the observability relation 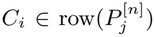, which is generically equivalent to the existence of a directed causal path *i* ⇝ *j* and corresponds to *r*_*i*⇝*j*_ *≃* 1 under the conditions described in Ref. [22].

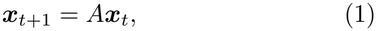

where ***x***_*t*_ ∈ ℝ^*d*^ is the state of the entire system at time *t* and *A*∈ ℝ^*d×d*^ is the system matrix. We assume that only individual components of the state are observed.

The observation of the *j*th component is written as

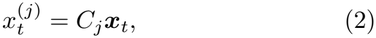

where

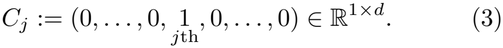

Although we focus on observations of individual components, the same framework applies to general linear partial observations.

The information accumulated over consecutive observations is represented by the observability matrix. A delay vector consisting of *n* consecutive observations is

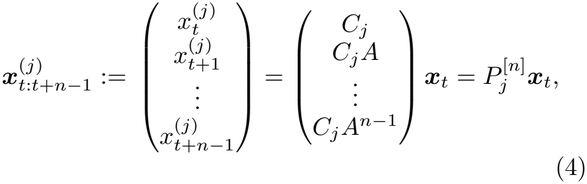

where

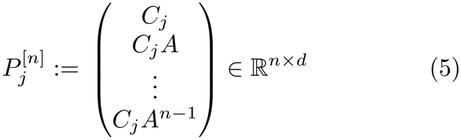

is the observability matrix associated with *x*^(*j*)^. Throughout this paper, superscripts in square brackets indicate delay lengths (e.g., ^[*n*]^ denotes *n* consecutive observations), whereas superscripts in parentheses identify observed components or sets of components. Each row of 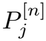 specifies a linear combination of the latent state revealed by one of the delayed observations. As *n* increases, row 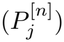 can only expand until no additional independent combinations are generated. By the Cayley Hamilton theorem, this row space is fully generated by *C*_*j*_, *C*_*j*_*A*, …, *C*_*j*_*A*^*d−*1^.

The row space of 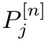 therefore characterizes which linear functionals of the latent state can be reconstructed from the delay coordinates of *x*^(*j*)^. If 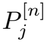 has full column rank, the entire latent state can in principle be reconstructed. Even when it does not, a linear quantity *v****x***_*t*_ can be reconstructed whenever 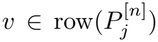. In particular, another component 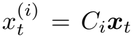 can be exactly reconstructed if

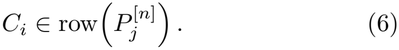

Equation 6 is equivalent to the existence of *M ∈* ℝ^1*×n*^ such that

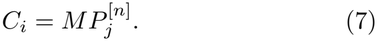

Using Eq. 4, this gives

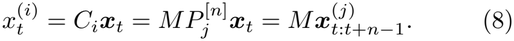

Thus, reconstructing a component does not require reconstruction of the entire latent state. The delays of *x*^(*j*)^ reconstruct exactly the linear quantities whose coefficient vectors lie in row 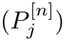[22, 30].

We can also interpret Eq. 6 in terms of the inclusion relation illustrated in Fig. 1B. The row space of 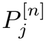 represents the information extractable from the delay coordinates of *x*^(*j*)^. Likewise, the row space of 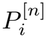 represents the information extractable from the delay coordinates of *x*^(*i*)^. If *x*^(*j*)^ is downstream of *x*^(*i*)^, the information extractable from *x*^(*j*)^ generically includes that extractable from *x*^(*i*)^, whereas the reverse inclusion does not hold. For sufficiently large *n*, this inclusion is expressed as

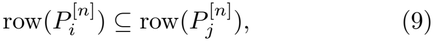

which is equivalent to Eq. 6.

Directed paths in the interaction graph can be identified through observability under generic choices of the system parameters [31]. Viewing the interactions encoded by *A* as a directed graph, we say that *i* causally influences *j*, denoted by *i* ⇝ *j*, when *j* can be reached from *i* through a directed path

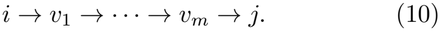

Causal influence in this sense includes both direct and indirect interactions [22].

The asymmetry between upstream and downstream observability provides information about causal direction (Fig. 1B). If *i* ⇝ *j*, influence originating from *i* propagates into the downstream observation *x*^(*j*)^, so sufficiently many delays of *x*^(*j*)^ can contain the information needed to reconstruct *x*^(*i*)^. Without a path in the reverse direction, influence originating from *j* does not generically propagate into *x*^(*i*)^, so the converse reconstruction is not expected.

For the linear dynamics considered here, this asymmetry has a precise observability characterization under generic conditions. We assume that each state variable has nonzero self dynamics, *A*_*kk*_ ≠ 0 for *k* = 1, …, *d*. For a fixed interaction structure and generic choices of its nonzero parameters, previous results establish that, for sufficiently large *n*,

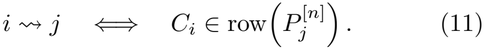

Here, generic means that the relation holds for almost all choices of the nonzero entries of *A* [32]. Exceptional parameter values producing exact cancellations or degeneracies are excluded [22, 30]. Equivalently,

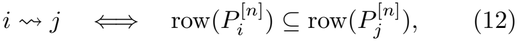

which represents the inclusion of extractable information illustrated in Fig. 1B. This reconstruction asymmetry also underlies causal inference methods such as convergent cross mapping (CCM) [21], although CCM uses nonlinear cross mapping rather than the linear criterion considered here.

Combining Eqs. 7 and 11, we obtain

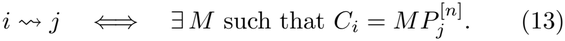

Equation 13 is a property of the system matrices and is independent of which trajectory is recorded. It therefore guarantees the reconstruction relation in Eq. 8 along every trajectory. Succar et al. [22] tested causal relations by comparing the rank of the Hankel matrix of *x*^(*j*)^ with that of the joint Hankel matrix constructed from the delay coordinates of *x*^(*i*)^ and *x*^(*j*)^.

## RESULTS

### Proposed regression-based test of observability

To facilitate the extension of observability-based causal inference to stochastic dynamics, we reformulate the established criterion as a linear regression problem using the delay vector of recorded time series (Fig. 2B), rather than comparing the ranks of Hankel matrices as in Ref. [22]. This regression-based formulation may also offer practical advantages in handling numerical errors and noisy recordings. For deterministic linear systems, the causal relation in Eq. 13 can be tested by linear regression of upstream samples on downstream delay vectors, provided that the recorded trajectory contains sufficient state information. For a recording of length *T* + *n−* 1, collect the observed upstream samples and downstream delay vectors as

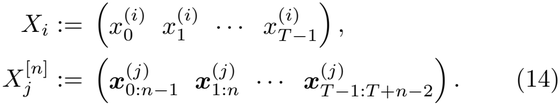

The regression tests whether there exists *M* such that 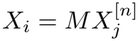.

The relation between this observable regression and structural observability is determined by the latent states visited during the recording. Let

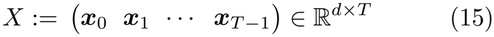

denote the corresponding latent trajectory matrix. Although *X* is not observed, Eq. 4 gives

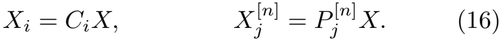

Exact regression on the recording is therefore equivalent to

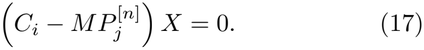

When rank(*X*) = *d*, right multiplication by *X* is injective for row vectors in ℝ^1*×d*^, so Eq. 17 is equivalent to 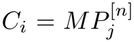. Under the generic conditions above, exact linear regression then identifies the causal path *i* ⇝ *j*. Combining this with Eq. 13, we obtain the following causal criterion when rank(*X*) = *d* and the number of delays is sufficiently large:

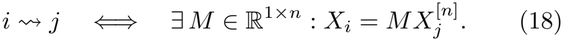

The regression coefficient itself is obtained from the observed data:

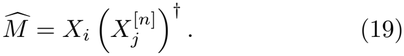

Thus, the structural observability relation can be tested through regression on recorded time series, although the validity of this test depends on the states sampled by the recording. Equation 17 also reveals a limitation shared with the Hankel-rank-based test of Succar et al. [22]: when *X* is rank deficient, the data-based criteria can be satisfied even without a causal pathway (Supplemental Material, “Limitations of the observability-based test”).

## KOOPMAN EIGENVALUES AND OBSERVABILITY-BASED CAUSAL INFERENCE

The regression-based method (Eq. 18) or the earlier method based on inclusion of row spaces (Eq. 12) test whether the information extractable from one observation is contained in that extractable from another. These criteria, however, leave implicit which components of the underlying dynamics constitute that information. Identifying these components would give a concrete dynamical interpretation of the inclusion illustrated in Fig. 1B: a causal pathway generically makes all dynamical modes accessible upstream also accessible downstream, whereas a hidden common input can produce shared modes alongside modes specific to each observation. We therefore examine how the information accessible from each observation evolves over time and whether this evolution provides another way to test its inclusion.

To describe this evolution, we introduce the Koopman operator [33], which advances functions of the system state by one time step. Successive applications to an observation function generate the function space corresponding to its observable subspace, whose dynamics can be decomposed into modes with characteristic decay rates and oscillation frequencies (Fig. 3). Under the generic and distinct-eigenvalue conditions stated below, observable subspace inclusion is equivalent to inclusion of the corresponding eigenvalue sets. This yields a complementary causal criterion based on spectra estimated separately from each observed time series. The same description also prepares the extension to stochastic dynamics, where the Koopman operator describes conditional expected evolution even when noise prevents exact trajectory reconstruction.

**Figure 3.**
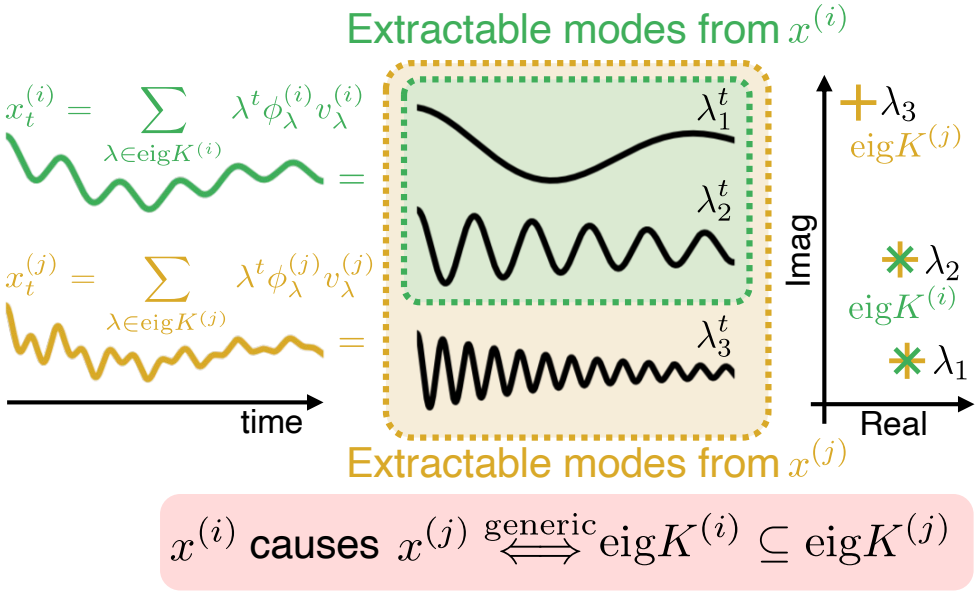
Koopman eigenvalue representation of observability. Each observed time series can be decomposed into Koopman modes associated with the eigenvalues of the Koopman operator. When a directed causal path *i* ⇝ *j* exists, the modes extractable from the upstream observation *x*^(*i*)^ (green) are generically included among those extractable from the downstream observation *x*^(*j*)^ (gold), which may contain additional modes. The complex-plane plot shows the eigenvalues accessible from *x*^(*i*)^ (green crosses) and *x*^(*j*)^ (gold plus signs), with shared eigenvalues indicated by overlapping markers. For generic linear systems with distinct eigenvalues, the existence of a directed causal path *i* ⇝ *j* is equivalent to the inclusion eig(*K*^(*i*)^) ⊆ eig(*K*^(*j*)^).

### Koopman mode decomposition of observed dynamics

To identify the dynamical modes accessible from each observation, we first represent the evolution of its observation function using the Koopman operator (Fig. 3). For the deterministic system in Eq. 1, the Koopman operator *K* acts on an observable *f* as

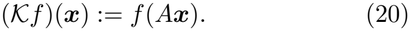

For the observation function *g*_*q*_(***x***) = *C*_*q*_***x***, applying *K* corresponds to advancing the observation by one time step:

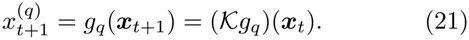

Thus, the time evolution of the observed component can be represented by successive applications of *K* to the observation function, *g*_*q*_, *Kg*_*q*_, *K*^2^*g*_*q*_, …, evaluated at a fixed state.

The information extractable from each observation in Fig. 1B can equivalently be represented by the Koopman Krylov space generated by its observation function. We define this space as

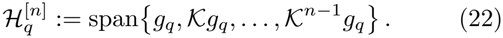

Since *K*^*k*^*g*_*q*_(***x***) = *C*_*q*_*A*^*k*^***x***, the observable subspace inclusion in Eq. 12 can equivalently be expressed, under the same generic conditions and for sufficiently large *n*, as

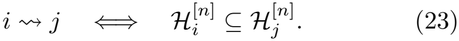

This represents the same inclusion of extractable information illustrated in Fig. 1B. Further details of the correspondence between Koopman Krylov spaces and observability are given in Supplemental Material, “Koopman spectral inclusion”.

To obtain a mode-based criterion for causal pathways from this Krylov-space inclusion, we first characterize the dynamical modes accessible from each observation. For sufficiently large *n*, 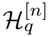 is invariant under *K* and coincides with the smallest invariant subspace generated by *g*_*q*_. Let *K*^(*q*)^ denote a matrix representation of the Koopman operator restricted to this subspace. Because the Koopman operator acts linearly on observation functions, this representation allows us to characterize their temporal evolution through Koopman eigenfunctions and eigenvalues. The modes accessible from observation *x*^(*q*)^ are characterized by the eigenvalues of *K*^(*q*)^ [34]. Let eig(*K*^(*q*)^) denote the set of eigenvalues of *K*^(*q*)^. Each eigenvalue *λ*_*r*_ *∈* eig(*K*^(*q*)^) has a corresponding nonzero eigenfunction *ϕ*_*r*_ satisfying

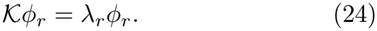

The invariant subspace is complexified when necessary. When *K*^(*q*)^ is diagonalizable, its eigenfunctions form a basis of this subspace, denoted by 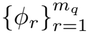, where *m*_*q*_ is its dimension. In particular, the observation function *g*_*q*_ and its Koopman iterates can be expanded as

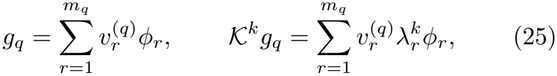

where 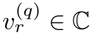 are the expansion coefficients. Evaluating this decomposition along a deterministic trajectory gives

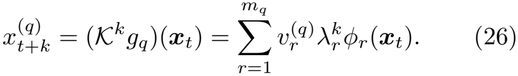

As illustrated in Fig. 3, the observed time series *x*^(*i*)^ and *x*^(*j*)^ can be decomposed into combinations of dynamical modes, such as the decaying oscillations shown in the figure. Each eigenvalue therefore determines the temporal factor of the corresponding Koopman mode [35]. For *λ*_*r*_ ≠ 0, writing 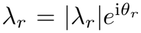 with *θ*_*r*_ = arg *λ*_*r*_, its magnitude determines growth or decay and its phase determines oscillation. For sampling interval Δ*t*, log| *λ*_*r*_| */*Δ*t* gives the corresponding growth or decay rate and *θ*_*r*_*/*Δ*t* gives the angular frequency.

### Causal pathways and Koopman eigenvalue inclusion

To turn the Krylov-space inclusion into a mode-based test of causal direction, we compare the Koopman eigenvalues accessible from different observations (Fig. 3). Because these Krylov spaces are invariant under the Koopman operator for sufficiently large *n*, their inclusion implies inclusion of the eigenvalues of the corresponding restricted operators. When *i* ⇝ *j*, the upstream dynamics are reflected in the downstream observation, so the modes accessible from *x*^(*i*)^ are generically also accessible from *x*^(*j*)^, as illustrated by the shared modes *λ*_1_ and *λ*_2_ in Fig. 3. The downstream observation may also contain additional modes arising from its own dynamics or other inputs, such as *λ*_3_ in Fig. 3. This yields the Koopman eigenvalue inclusion for generic linear systems with distinct eigenvalues:

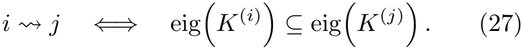

In contrast, when two observations are driven by a hidden common input without a causal pathway between them, they can share eigenvalues associated with the common input, but this generally produces only partial overlap rather than inclusion. The correspondence with observability and the proofs of both implications are given in Supplemental Material, “Koopman spectral inclusion”.

The eigenvalue inclusion relation connects our causal criterion to spectral analyses widely used in neuroscience. Oscillation frequencies and their associated power are commonly used to characterize neural activity and its relation to brain function. Under the generic conditions of our linear framework, the inclusion relation predicts that all dynamical modes accessible from an upstream neural observation are also accessible from a downstream observation, which may contain additional modes. These modes are characterized by their oscillation frequencies and growth or decay rates, while their relative powers can differ between regions. Asymmetric inclusion of the mode sets estimated from neural recordings could therefore provide information about which region is upstream or downstream.

### Hankel DMD estimation of deterministic recordings

The Koopman eigenvalues used in our causal criterion can also be estimated from delay coordinates, following the same basic principle as the regression-based approach above. For deterministic recordings, Hankel DMD provides such estimates [36, 37]. For component *q*, define the delay matrix and its one-step-shifted counterpart by

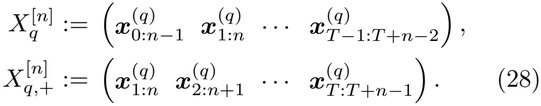

These observed matrices factor as

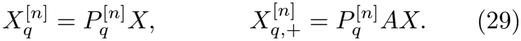

Hankel DMD estimates the linear evolution between the two delay matrices as

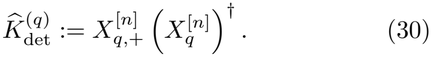

Restricted to the independent data coordinates that span the delay generated space, the eigenvalues of this estimate recover those of *K*^(*q*)^ when the recording resolves the corresponding modes [37, 38]. The Koopman eigenvalues estimated separately from *x*^(*i*)^ and *x*^(*j*)^ can then be compared using Eq. 27.

## CAUSAL INFERENCE IN STOCHASTIC SYSTEMS

We now extend observability-based causal inference to stochastic time series through two complementary criteria: time-lagged covariance regression and stochastic Koopman eigenvalue inclusion. For the linear stochastic systems considered here, the structural observability relation and the Koopman eigenvalues accessible from linear observations remain unchanged. However, dynamical and observation noise generally prevent exact trajectory reconstruction (Fig. 4, left) and can bias direct estimation of stochastic Koopman eigenvalues from delay coordinates [39]. We therefore use time-lagged covariances to remove direct noise contributions in the first criterion (Fig. 4, right) and noise-resistant Hankel DMD [29] to estimate stochastic Koopman eigenvalues in the second.

**Figure 4.**
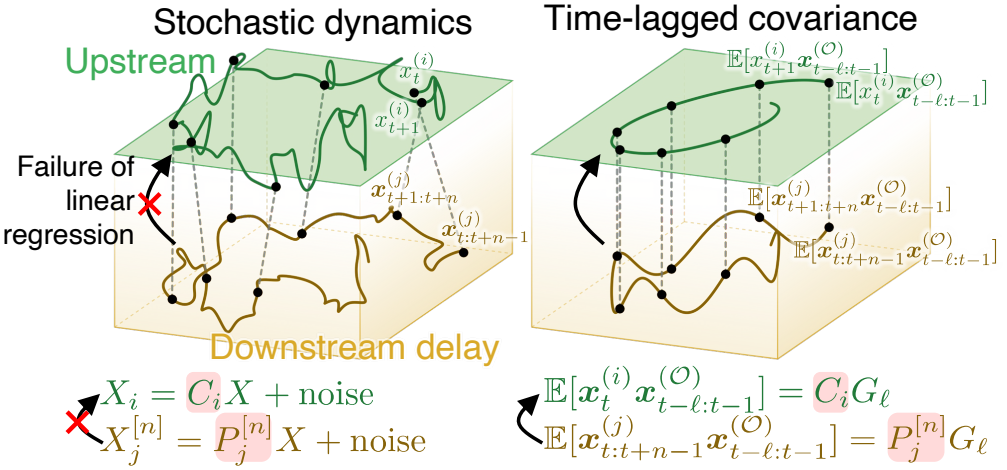
Recovering observability from noisy time series using time-lagged covariances. **Left:** In stochastic dynamics, dynamical and observation noise enter the upstream observations and downstream delay coordinates in addition to their latent-state contributions *C*_*i*_*X* and 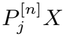. These noise contributions generally prevent exact linear reconstruction of individual observed trajectories even when 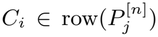. **Right:** Taking covariances of both observations with the same past observation vector 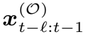 removes the direct contributions of subsequent dynamical and observation noise. The resulting covariance matrices satisfy 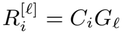 and 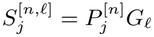, so linear regression between these matrices can test the observability relation when *G*_*l*_ retains sufficient state information.

### Effects of noise on delay-coordinate reconstruction

To clarify the difficulty of extending regression-based causal inference to stochastic recordings, we examine how dynamical and observation noise generally prevent exact finite-delay reconstruction even when the structural observability relation remains valid (Fig. 4, left). We consider the discrete time stochastic linear system

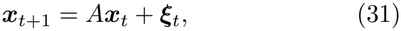

where ***ξ***_*t*_ *∈* ℝ^*d*^ is Gaussian white dynamical noise. We assume 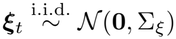 and 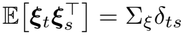, where *δ*_*ts*_ represents the Kronecker delta. The noisy observation of component *j* is

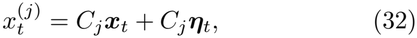

where ***η***_*t*_ *∈* ℝ^*d*^ is Gaussian white observation noise satisfying 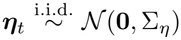 and 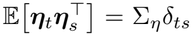. The dynamical noise, observation noise, and initial state are assumed to be mutually independent.

Dynamical and observation noise enter the delay coordinates in addition to the contribution from the latent state. From Eq. 31, the *k* step ahead observation is

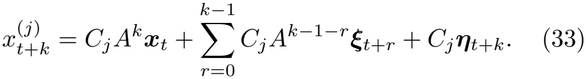

Therefore the delay vector is,

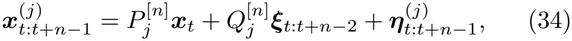

where

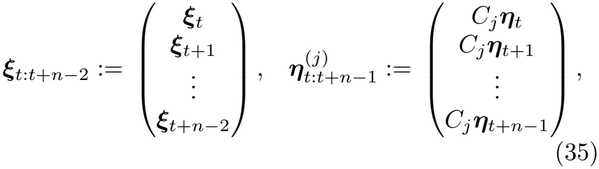

and

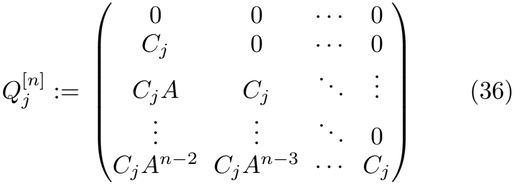

collects the contributions of dynamical noise to the delay coordinates.

Stochasticity changes the realized delay vectors but not the structural observability relation determined by *A* and the observation functions. Thus, if *i* ⇝ *j*, Eq. 11 still gives

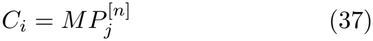

for sufficiently large *n*. However, substituting Eqs. 32 and 34 gives

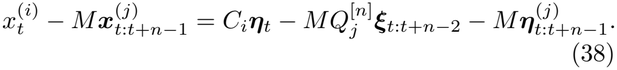

Thus, dynamical and observation noise generally prevent exact linear reconstruction from finite delay coordinates even when the structural observability condition is satisfied. Unlike the deterministic case in Eq. 17, exact regression on the observed data therefore cannot be used to determine whether 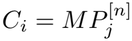 holds.

Direct linear regression on delay coordinates therefore no longer provides the deterministic distinction between presence and absence of a causal path. This limitation is also directly relevant to reconstruction-based causal approaches such as CCM, whose deterministic rationale relies on state space reconstruction [26].

We remark that representing white noise as hidden deterministic dynamics does not restore a finite delay reconstruction criterion. An exact deterministic representation of arbitrarily many independent white-noise terms requires an increasing number of hidden degrees of freedom; when dynamical noise also enters the downstream component, the number of downstream delays required to reconstruct the upstream variable likewise diverges. The detailed argument is given in Supplemental Material, Sec. Why a finite-dimensional linear deterministic augmentation does not restore finite delay reconstruction.

### Causal inference by time-lagged covariance regression

To test causal pathways despite the failure of exact delay-coordinate regression in stochastic recordings, we use time-lagged covariance regression to remove direct noise contributions while retaining the structural observability relation. The key is to correlate both the upstream observation and the downstream delay vector with the same earlier observations (Fig. 4, right). These past observations can remain informative about the current latent state while being independent of the dynamical and observation noise entering the observations at time *t* and later. This use of temporally separated observations is closely related to noise-resistant stochastic Koopman eigenvalue estimation [29] and stochastic subspace identification based on past–future projections [40].

Let *O* = *{q*_1_, …, *q*_*m*_*}* denote the observed components. We define the past delay vector as

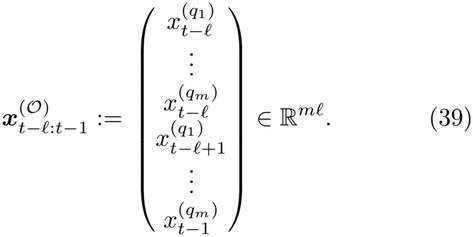

For the pairwise comparison below, we use *O*= {*i, j}* and work with centered stationary variables. Because this past vector contains only observations before time *t*,

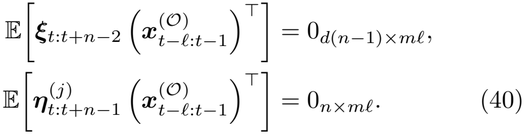

These independence relations leave a common dependence on the current latent state in both covariance matrices. Define

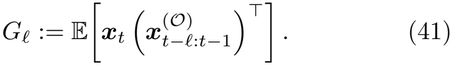

Using Eq. 34, the relevant time-lagged covariance matrices become

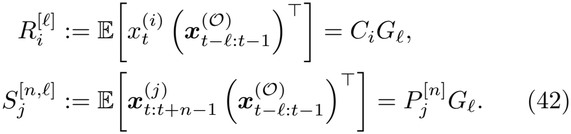

Thus, *C*_*i*_ and 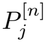 are multiplied by the same covariance factor *G*_*l*_, while the direct contributions of dynamical and observation noise vanish.

Because the two covariance matrices share the same right factor, their regression relation recovers structural observability whenever *G*_*l*_ retains the required latent information. The relation

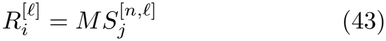

is equivalent to

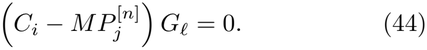

If rank(*G*_*l*_) = *d*, right multiplication by *G*_*l*_ is injective for row vectors in ℝ^1*×d*^, and Eq. 44 is equivalent to 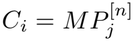. Under the same generic conditions as in Eq. 11 and for sufficiently large *n*,

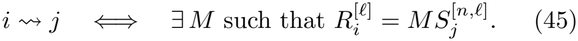

Full row rank of *G*_*l*_ is a simple sufficient condition rather than a necessary one; for a particular pair, it is sufficient that the covariance with the chosen past distinguish *C*_*i*_ from every row in row 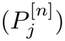. Equation 44 is the stochastic analogue of Eq. 17: the deterministic trajectory matrix *X* is replaced by the state past covariance *G*_*l*_. Dynamical noise can repeatedly excite modes that would otherwise decay, which can help *G*_*l*_ retain information that is lost from a single deterministic trajectory, although the required rank is not guaranteed.

With finite recordings, the population relation is fitted on training data and evaluated on separate test data. For *s ∈ {*train, test*}*, let 𝒯_*s*_ denote the valid time indices and *T*_*s*_ := |𝒯_*s*_|. After centering each dataset,

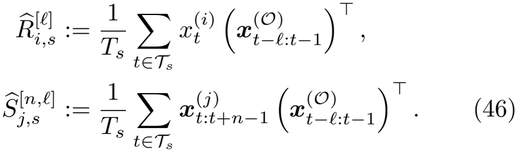

The regression coefficient is estimated from the training data as

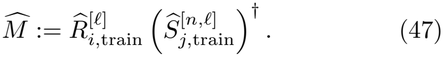

In the numerical examples, agreement on the test data is summarized by

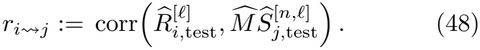

When *i* ⇝ *j* and the observability and rank conditions are satisfied, Eq. 45 holds in the population and *r*_*i*⇝*j*_ *→* 1 as the covariance estimates converge. When no causal path exists, the exact population relation does not generically hold, so *r*_*i*⇝*j*_ does not generally approach 1 and can instead take an intermediate value. In particular, it need not approach 0, because a hidden common input can still induce statistical dependence between the covariance matrices. Thus, the criterion for causal inference is whether *r*_*i*⇝*j*_ is sufficiently close to 1, rather than whether it is substantially greater than 0.

### Causal inference by stochastic Koopman eigenvalue inclusion

As in the deterministic case, we can also formulate a causal criterion based on Koopman eigenvalue inclusion for linear stochastic systems. For the stochastic dynamics in Eq. 31, the stochastic Koopman operator [41] is defined by

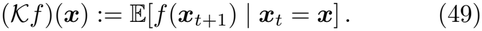

For the latent linear observation *g*_*q*_(***x***) = *C*_*q*_***x***, zero-mean dynamical noise gives

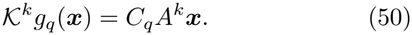

Thus, the stochastic Koopman operator acts on these linear observables in the same way as the deterministic Koopman operator, preserving the dynamical modes and eigenvalues accessible from each observation.

The Koopman eigenvalue inclusion criterion therefore also applies in the stochastic system:

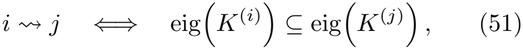

under the same generic and distinct eigenvalue conditions as Eq. 27. Thus, stochasticity changes how these Koopman eigenvalues are estimated from recordings rather than the inclusion relation for these linear observables.

### Estimation of stochastic Koopman eigenvalues

To test Koopman eigenvalue inclusion from noisy recordings, we need to estimate the eigenvalues accessible from each observation without relying on direct regression between noisy delay coordinates. Direct Hankel DMD can yield biased estimates of stochastic Koopman eigenvalues from noisy delay coordinates [42]. Noise enters both the predictor delay coordinates and their one-step-shifted counterparts, and overlapping delay windows can share the same noise realizations. The regression error relative to the latent Koopman evolution can therefore be correlated with the predictor. Zero mean noise alone does not remove these second order correlations, so direct delay regression can remain biased even for long recordings [29]. This motivates estimation from temporally separated covariance matrices.

Noise-resistant Hankel DMD estimates the stochastic Koopman eigenvalues accessible from each noisy observation by replacing direct delay regression with covariance against earlier observations [29]. For each *q* ∈ {*i, j}*, define the state past covariance using only the past of that observation,

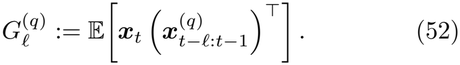

The corresponding population covariance matrices are

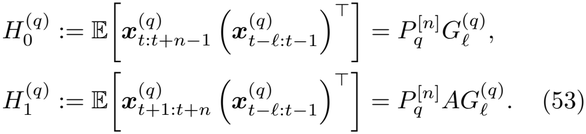

Because the second factor contains only observations before time *t*, the dynamical noise entering the current and shifted delay windows from time *t* onward is independent of it. The observation noise in the two factors is also independent because their time indices do not overlap. The direct noise contributions therefore vanish from these population covariance matrices.

Specifically, a matrix representation of the Koopman operator in the delay coordinates satisfies

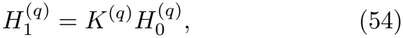

and can be chosen as

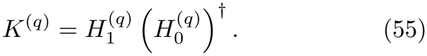

The past reference serves a different purpose in time-lagged covariance regression and in stochastic Koopman eigenvalue estimation. The covariance regression criterion compares *i* and *j* directly, so 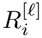 and 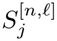 must use the same past vector 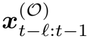. Stochastic Koopman eigenvalue estimation instead treats each observation separately. Each observation therefore requires only a past reference that retains sufficient information to identify its accessible Koopman eigenvalues, and 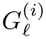 and 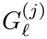 can be constructed separately.

With finite data, for valid time indices 𝒯 and *T* := |𝒯|, we estimate

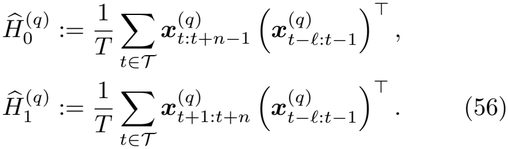

After retaining the independent covariance coordinates, we estimate

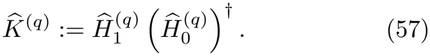

Under the conditions for noise-resistant Hankel DMD, the eigenvalues of 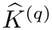 converge to the Koopman eigenvalues represented by the corresponding observation [29]. We therefore estimate the stochastic Koopman eigenvalues from *x*^(*i*)^ and *x*^(*j*)^ independently and evaluate the inclusion relation in Eq. 51.

### Comparison with existing causal inference methods

To clarify how our observability-based criteria differ from existing methods in distinguishing causal pathways from dependence induced by hidden common inputs, we compare them with prediction-based methods, including Granger causality (GC), delay-coordinate reconstruction methods, represented here by convergent cross mapping (CCM), and state-space modeling approaches.

#### Prediction-based methods

Granger causality (GC), a representative prediction-based method, identifies causal influence through predictive improvement [4]. Specifically, *x*^(*i*)^ is said to Granger-cause *x*^(*j*)^ if the past of *x*^(*i*)^ improves prediction of the future of *x*^(*j*)^ beyond what can be achieved from the histories of the other observed variables. GC therefore characterizes causal influence in terms of directed predictive dependence among the observed time series.

Some other existing approaches also share methodological similarities with our methods but rely on predictive contribution as in GC, rather than observable information inclusion. For example, Koopman-based causal inference approaches have proposed operator-theoretic characterizations of causal dependence, but their practical inference procedures evaluate improvements in prediction when additional variables are included [43, 44]. Similarly, input preferential subspace identification (IPSID), although not primarily intended for causal inference, uses past–future covariance-based subspace identification and analyzes the eigenvalues of the identified dynamics, but selects latent components based on their contribution to predicting future behavior [45].

Previous studies have shown that prediction-based causal inference can falsely indicate causal pathways when predictive improvement arises from unobserved common inputs [43, 46]. When *x*^(*i*)^ and *x*^(*j*)^ are both driven by an unobserved variable, the past of *x*^(*i*)^ can contain information about that common input and thereby improve prediction of *x*^(*j*)^, even when no directed path *i* ⇝ *j* exists. Thus, predictive improvement alone does not establish the existence of a directed causal path under partial observation.

In contrast, our observability-based criteria avoid such false positives by testing full inclusion of observable information rather than mere predictive improvement. Although a hidden common input can make *x*^(*i*)^ and *x*^(*j*)^ share information, the information accessible from *x*^(*i*)^ is not generically fully contained in that accessible from *x*^(*j*)^ when no directed path *i* ⇝ *j* exists, i.e., *C*_*i*_ *∉* 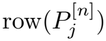. Our criteria can therefore distinguish a directed causal path from dependence induced by a hidden common input under the generic conditions.

#### Delay-coordinate reconstruction methods

Convergent cross mapping (CCM), a representative delay-coordinate reconstruction method, infers causal direction from reconstructed state spaces [21]. If *x*^(*i*)^ causally influences *x*^(*j*)^, information about *x*^(*i*)^ is expected to be encoded in the reconstructed state space of *x*^(*j*)^, allowing *x*^(*i*)^ to be estimated from delays of *x*^(*j*)^. The accuracy of this reconstruction is quantified by the Pearson correlation coefficient 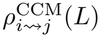 between *x*^(*i*)^ and its estimate from delays of *x*^(*j*)^, using a library of size *L*. In practice, an increase and subsequent convergence of 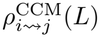 with increasing *L* are commonly used as evidence for causal influence. An advantage of CCM over our proposed criteria is its applicability to nonlinear deterministic dynamics.

However, a fundamental limitation of CCM when applied to stochastic systems is the lack of a clear criterion for determining whether a causal pathway exists. First, an increase and subsequent convergence of 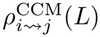 does not necessarily indicate a causal pathway, because an unobserved common input can make one observation informative about the other even without a directed path. Alternatively, requiring 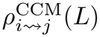 to approach unity would not provide a reliable criterion either, because future dynamical noise generally prevents exact reconstruction from a finite number of delays even when a causal path exists. Consequently, convergence below unity cannot distinguish the absence of a causal path from reconstruction errors caused by stochastic noise. Although a recent study extended CCM to stochastic dynamics [47], it did not establish a universal limiting value of 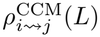 as a criterion for causal pathways.

In contrast, our observability-based criteria specify explicit conditions that should hold when a causal path exists, rather than relying on the increase in 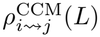. Our time-lagged covariance criterion requires 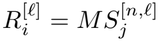, corresponding to *r*_*i*⇝*j*_*→* 1 in the large data limit, while our Koopman criterion requires eig(*K*^(*i*)^) *⊆* eig(*K*^(*j*)^). Because an unobserved common input alone does not generically satisfy either condition, these criteria provide explicit conditions for distinguishing a causal path from dependence induced by a common input.

#### State-space modeling

State-space modeling is widely used to infer neural interactions from partial observations by estimating dynamical models with latent states. These approaches include dynamic causal modeling (DCM) [18], as well as linear state-space identification methods such as N4SID [40] and the Kalman-filter-based expectation-maximization (EM) algorithm [48].

However, hidden-state coordinates are not uniquely determined by the observed data, so different state-space representations can reproduce the same observed dynamics while yielding different apparent connections in the state transition matrix [17]. Consequently, interpreting estimated transition-matrix entries directly as causal connections can be misleading.

In contrast, the observability relation underlying our criteria is invariant under invertible transformations of hidden-state coordinates. Our criteria therefore avoid spurious connections arising solely from the choice of hidden-state coordinates, although their interpretation as causal pathways still requires the generic conditions established above. An explicit example and derivation are given in Supplemental Material, “Coordinate invariance of observability despite coordinate dependence of the state transition matrix”.

## NUMERICAL EXAMPLES IN A PARTIALLY OBSERVED NEURAL CIRCUIT MODEL

To test whether the proposed criteria identify genuine causal pathways without mistaking dependence induced by hidden common inputs for causality, we examined a simplified model of a causal inference problem commonly encountered in neuroscience. The objective is to identify brain regions that causally influence a region associated with behavioral output, such as muscle movement. Identifying such influences is important, for example, when seeking to control behavior by applying external inputs to relevant brain regions [49]. We considered three neural regions, each represented by a two-dimensional linear stochastic subsystem, with region 3 assumed to be strongly associated with behavioral output (Figs. 5A, 6A). Region 1 is directly connected to region 3, whereas region 2 has no causal pathway to region 3. However, because region 1 also provides input to region 2, regions 2 and 3 exhibit correlated activity due to their common input from region 1. Distinguishing the genuinely causal region 1 from the spuriously correlated region 2 is challenging because, in practice, the underlying causal pathways are unknown, and we must determine whether an observed region causally influences region 3 using only the available neural recordings.

**Figure 5.**
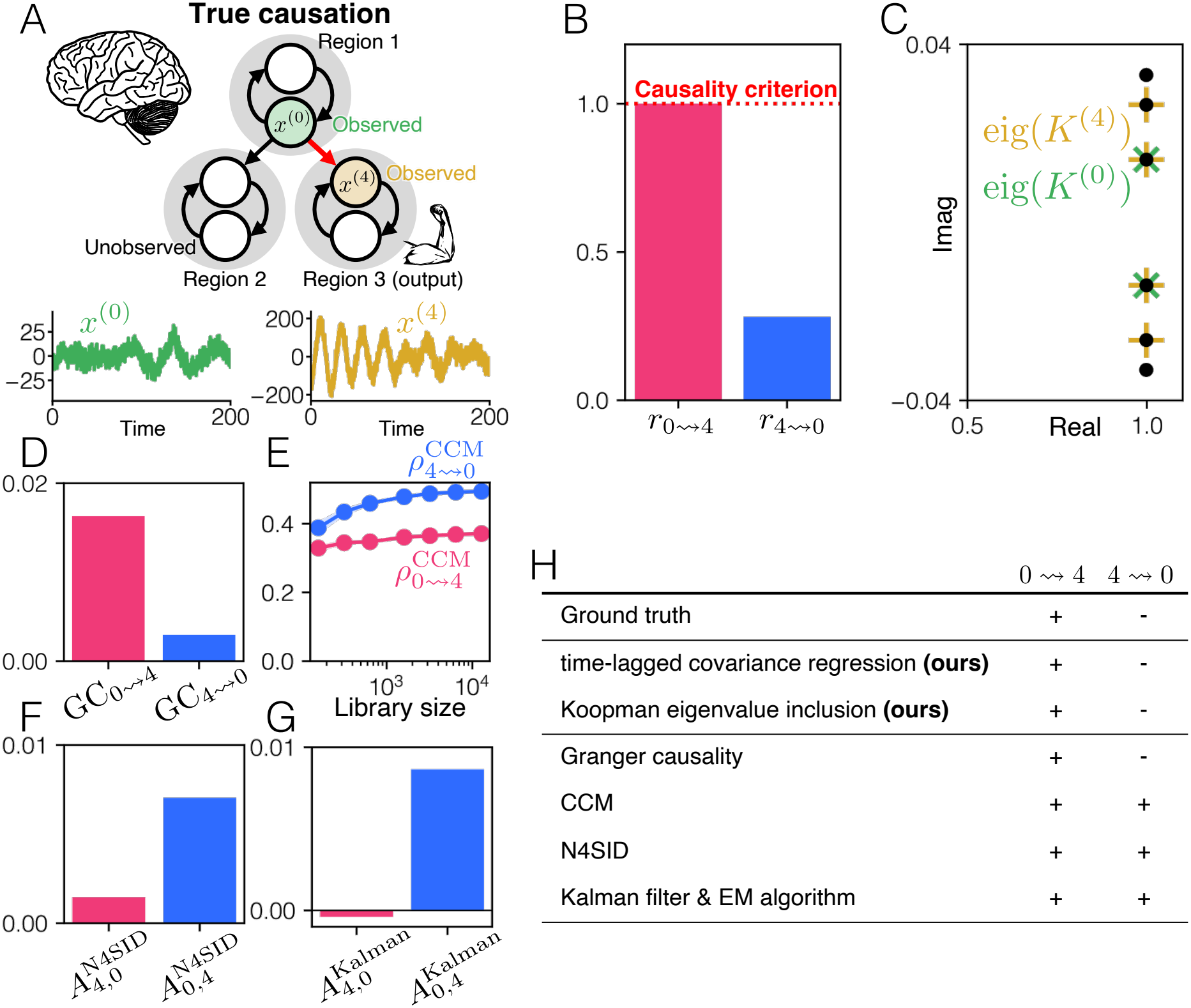
Numerical example with a true causal pathway to an output-related neural region. (**A**) A simplified three-region network with a directed pathway from region 1 to the output-related region 3; the observed components are *x*^(0)^ and *x*^(4)^, and the remaining components are hidden. Each region is represented by two coupled dynamical variables, and the displayed recordings include observation noise. (**B**) Time-lagged covariance regression yields *r*_0⇝4_ *≃* 1 in the true causal direction and *r*_4⇝0_ *<* 1 in the reverse direction, both consistent with our causality criterion (red dotted line). (**C**) Stochastic Koopman eigenvalues estimated separately from *x*^(0)^ (green crosses) and *x*^(4)^ (gold plus signs), with exact system eigenvalues shown as black points. The inclusion eig(*K*^(0)^) ⊆ eig(*K*^(4)^) supports 0 ⇝ 4, whereas the reverse inclusion does not hold. (**D**) Pairwise GC gives a substantially larger score in the true direction 0 *→* 4, although the reverse-direction score is also nonzero. (**E**) CCM cross-map skill as a function of library size for both inferred causal directions. Cross-map skill is higher in the noncausal reverse direction 4 ⇝ 0, whereas its increase in the true direction is less pronounced. Points and lines indicate the mean over 20 randomly sampled libraries; shaded regions indicate 95% confidence intervals for that mean conditional on the simulated time series. (**F**) N4SID gives nonzero standardized state transition coefficients in both directions, with a larger magnitude in the noncausal reverse direction 4 *→* 0. (**G**) The Kalman-filter-based EM algorithm also gives nonzero coefficients in both directions, with a larger magnitude in the reverse direction. (**H**) Summary of the true causal structure and the qualitative classifications shown by the six methods.

**Figure 6.**
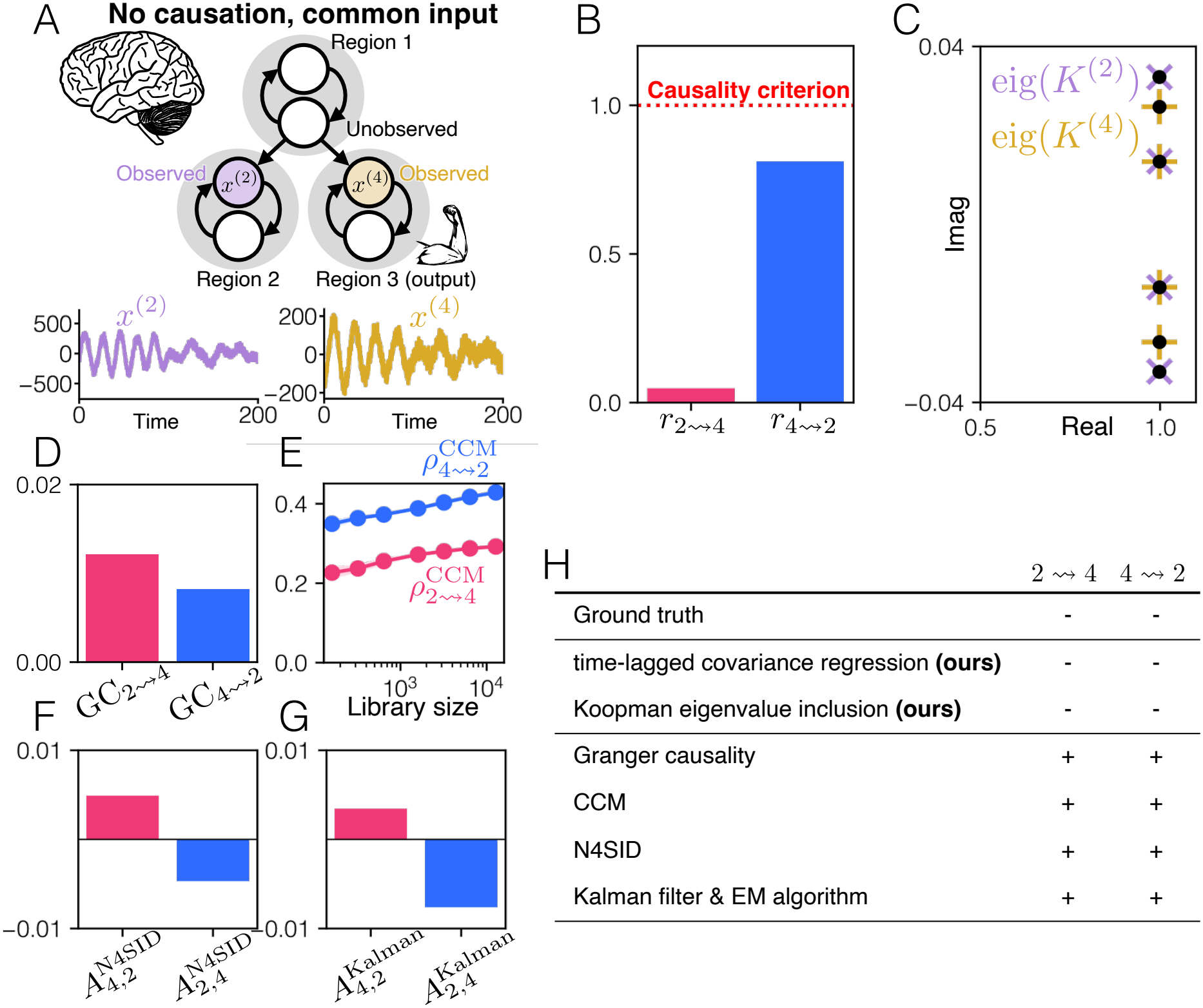
Numerical example with a hidden common input but no causal pathway between the observed regions. (**A**) Regions 2 and 3 receive input from the unobserved region 1, but neither region influences the other through a directed path. The recorded components are *x*^(2)^ and *x*^(4)^, and their time series include observation noise. (**B**) Time-lagged covariance regression yields *r*_2⇝4_ *<* 1 and *r*_4⇝2_ *<* 1, both consistent with the absence of causal pathways in either direction according to our criterion (red dotted line). (**C**) Stochastic Koopman eigenvalues estimated from *x*^(2)^ (purple crosses) and *x*^(4)^ (gold plus signs), with exact system eigenvalues shown as black points. The observations share eigenvalues associated with the common input, but neither estimated eigenvalue set is included in the other. (**D**) Pairwise GC gives positive scores in both directions despite the absence of a causal path. (**E**) CCM skill increases with library size in both directions even though neither causal pathway exists. Points and lines indicate the mean over 20 randomly sampled libraries; shaded regions indicate 95% confidence intervals for that mean conditional on the simulated time series. (**F**) N4SID gives nonzero standardized state transition coefficients in both directions despite the absence of a causal path. (**G**) The Kalman-filter-based EM algorithm also gives nonzero coefficients in both directions. (**H**) Summary of the true causal structure and the qualitative classifications shown by the six methods.

We therefore considered two observational settings using this six-dimensional system. First, we examined whether the genuine causal pathway from region 1 to region 3 could be identified when only activity from these two regions was recorded (Fig. 5A). Second, we examined whether causality from region 2 to region 3 could be correctly rejected when only activity from these two regions was recorded, despite their dependence induced by the unobserved region 1 (Fig. 6A). To validate the theoretical arguments presented in the preceding section, we compared time-lagged covariance regression and Koopman eigenvalue inclusion with GC, CCM, N4SID, and the Kalman-filter-based EM algorithm. Full simulation parameters and inference procedures are given in Sec. Materials and Methods.

### True causation

In the true-causation configuration, the observed components *x*^(0)^ and *x*^(4)^ from regions 1 and 3 were connected by a causal pathway 0 ⇝ 4, but not by a reverse pathway 4 ⇝ 0 (Fig. 5A). The remaining state components, including region 2, were unobserved, so the causal direction had to be inferred from the two noisy recordings.

Both proposed criteria correctly identified 0 ⇝ 4 and rejected the reverse direction (Fig. 5B,C). For time-lagged covariance regression, we obtained *r*_0⇝4_ *≃* 1 in the true causal direction and *r*_4⇝0_ *<* 1 in the reverse direction, both consistent with our causality criterion.

For the Koopman criterion, the eigenvalues accessible from *x*^(0)^ were included among those accessible from *x*^(4)^, eig(*K*^(0)^) *⊆* eig(*K*^(4)^), but the reverse inclusion did not hold. Thus, the two observability-based criteria recovered the directed pathway from the two noisy recordings. In contrast, existing methods can give ambiguous or misleading indications of causal direction even when a genuine causal pathway exists, highlighting the importance of our proposed criteria (Fig. 5D–G). Pairwise GC yielded a substantially larger score for the true direction 0 *→* 4, but the reverse-direction score was also nonzero (Fig. 5D). CCM showed higher cross-map skill for the noncausal reverse direction 4 ⇝ 0, than for the true direction, whereas the increase with library size was less pronounced for the true direction than for the noncausal reverse direction (Fig. 5E). One possible explanation for why CCM does not work as expected is that upstream activity carries predictive information about downstream activity, allowing the reverse cross map to improve even without a reverse causal pathway. Moreover, since increasing the library size simply improves nearest-neighbor reconstruction for noisy time series, an increase in accuracy with library size, which was used as an indicator of true causation in CCM applications, does not necessarily indicate a causal pathway. Finally, state-space modelings (N4SID and the Kalman-filter-based EM algorithm) both yielded nonzero standardized state transition coefficients in both directions, with larger magnitudes in the noncausal reverse direction 4 *→* 0 than in the true direction 0*→* 4 (Figs. 5F and G). Thus, estimating a state-space model from the observed dynamics did not resolve the ambiguity in causal direction. These results highlight the advantages of our criteria when existing methods provide ambiguous or misleading indications of causal direction.

### No causation with an unobserved common input

In the common-input configuration, we recorded *x*^(2)^ from region 2 and *x*^(4)^ from region 3, which received input from the unobserved region 1 but had no causal pathway between them (Fig. 6A). The other state components also remained unobserved. Thus, unlike the first example, any dependence between the two recordings could arise without a causal pathway in either direction.

Both proposed criteria correctly rejected causal pathways in either direction despite the dependence induced by the hidden input (Fig. 6B,C). For time-lagged covariance regression, we obtained *r*_2⇝4_ *<* 1 and *r*_4⇝2_ *<* 1, both consistent with our causality criterion. For the Koopman criterion, the observations shared eigenvalues associated with their common upstream dynamics, but each also exhibited eigenvalues absent from the other. Consequently, neither eig(*K*^(2)^) *⊆* eig(*K*^(4)^) nor eig(*K*^(4)^) *⊆* eig(*K*^(2)^) held. The criteria thus distinguished shared dynamical information from the directed inclusion relation expected for a causal pathway.

In contrast, existing methods can give false-positive indications of causality under an unobserved common input, demonstrating the advantage of our proposed criteria (Fig. 6D–G). Pairwise GC gave nonzero scores in both directions despite the absence of either causal pathway (Fig. 6D). This may arise because the history of either observed variable contains information about the hidden driver that improves prediction of the other variable. Similarly, CCM skill increased with library size in both directions, consistent with the common input making each observed time series informative about shared dynamics (Fig. 6E). This increase also reflects improved reconstruction from larger libraries in the presence of dynamical and observation noise, rather than a directed causal influence between the recorded regions. Both N4SID and the Kalman-filter-based EM algorithm also yielded nonzero standardized state transition coefficients between the observed components despite the absence of a causal pathway in either direction (Figs. 6F and G). Such spurious couplings can arise from the nonuniqueness of hidden-state coordinates in state-space models. The comparison therefore illustrates how existing methods can give false-positive indications of causality in the presence of an unobserved common input, whereas our criteria correctly rejected both directions.

## SUMMARY AND DISCUSSION

We developed an observability-based framework for distinguishing directed causal paths from dependence induced by unobserved common inputs in partially observed linear stochastic dynamics. The framework tests whether the dynamical information extractable from one observation is fully contained in that from another, using time-lagged covariance regression and Koopman eigenvalue inclusion. Numerical examples demonstrated that both criteria identify genuine directed paths while rejecting spurious dependence caused by an unobserved common input, even when existing methods falsely indicate causality.

Our observability-based criteria could complement existing methods for identifying neural interactions, providing a basis for investigating how these interactions contribute to neural computation and behavior. Existing methods such as DCM and GC have been used to investigate directed neural interactions in diverse contexts, including sensory processing, attention, and motor control [18, 50, 51]. An important additional question in these settings is whether an inferred directional interaction reflects a directed causal pathway or dependence induced by an unobserved common input. In visual attention experiments, our criteria could help test whether interactions between parietal and visual regions [18] reflect pathways for top-down modulation or shared activity driven by an unobserved source. Similarly, in motor tasks, they could help determine whether somatosensory or parietal populations [51] have directed causal pathways to motor cortex, identifying candidate routes for sensorimotor integration rather than merely correlated activity driven by shared inputs. More broadly, our criteria could help identify directed pathways between neural populations, providing a basis for investigating how information is transmitted and integrated across neural circuits to support computation and behavior.

An important direction for future work is to extend the proposed criteria to nonlinear stochastic dynamics. For nonlinear systems, the relation between causal structure and reconstructability is no longer described by a finite-dimensional linear observability matrix [52], and the Koopman representation may also be infinite-dimensional. In particular, eigenvalue inclusion becomes difficult to use when the relevant point spectrum becomes dense, and a criterion based on individual eigenvalues is not directly applicable when continuous spectrum is important [53]. The time-lagged covariance approach does not require identification of individual Koopman eigenvalues and may therefore offer an alternative when spectral crowding complicates eigenvalue-based inference. However, its present derivation relies on a linear reconstruction relation, and whether regression of covariance matrices can test the corresponding information inclusion in nonlinear systems remains unclear. One possible extension is to consider nonlinear or feature-space representations [54, 55], while examining whether time shifts can still eliminate the direct contributions of noise.

A practical limitation of our framework is the lack of statistical decision rules needed to apply the proposed criteria to experimental data. In theory, the time-lagged covariance criterion gives *r*_*i*⇝*j*_ *≃* 1 in the large-data limit, and the Koopman criterion gives an exact inclusion relation between eigenvalue sets. With finite observations, however, the regression correlation will deviate from unity and corresponding eigenvalues estimated separately from two time series will not coincide exactly. A practical analysis therefore requires a principled way to determine whether deviations from unity or from spectral inclusion are consistent with finite-sample estimation error. Developing such statistical decision rules could facilitate applications of the proposed framework to noisy experimental data, not only in neuroscience but also in other fields involving partially observed linear stochastic systems.

## MATERIALS AND METHODS

### Linear stochastic systems for numerical examples

Both numerical examples used a single six-dimensional linear stochastic system as a simplified model of three interconnected neural regions (Figs. 5A and 6A). Each region was represented by two dynamical variables, with Region 3 interpreted as a neural region associated with behavioral output; behavioral output itself was not simulated. We generated one trajectory and varied only the pair of scalar components treated as observed in the two examples.

The continuous time dynamics were

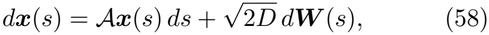

where ***x***(*s*) ∈ ℝ^6^, *D* ∈ ℝ^6*×*6^ is the positive definite diffusion matrix, and ***W*** (*s*) is a six-dimensional standard Wiener process. We used *D* = *I*_6_ and the drift matrix

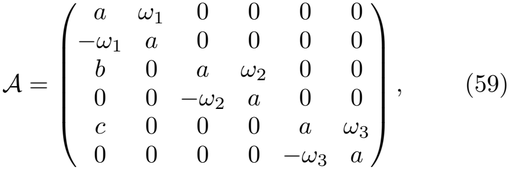

with *a* = −0.01, 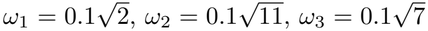, *b* = 5, and *c* = 1. The pairs (0, 1), (2, 3), and (4, 5) represent Regions 1, 2, and 3, respectively; the nonzero couplings *b* and *c* provide directed input from Region 1 to Regions 2 and 3, with no causal path between Regions 2 and 3.

The process was sampled at Δ*s* = 0.1 over 0 *≤ s <* 10^4^, yielding 10^5^ time points. The corresponding discrete time transition matrix is

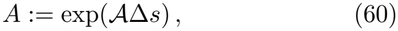

where *A* is the transition matrix used throughout the theoretical analysis. Defining the sampled state as ***x***_*t*_ := ***x***(*t*Δ*s*), the exact discretization of Eq. 58 gives

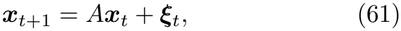

which has the same form as Eq. 31.

To generate the trajectory from the stationary distribution, we first calculated the stationary state covariance

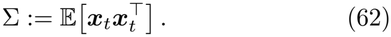

Because the process has zero mean, Σ is determined by the continuous time Lyapunov equation

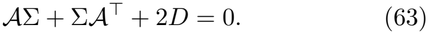

The initial state was sampled as ***x***_0_ *~ N* (**0**, Σ). For the exact discrete time sampling in Eq. 61, the dynamical noise is therefore distributed as

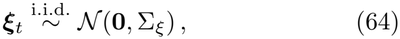

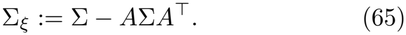

Thus, both the stationary distribution and the dynamical noise in the sampled process are consistent with the continuous time system.

The simulated trajectory was converted to noisy observations using the same observation model as in the theoretical analysis. For each recorded component *q*, we used

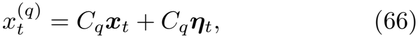

where 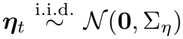 is independent of the latent dynamics, with a single observation-noise covariance for the full system,

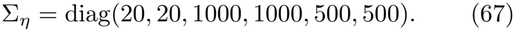

In Example 1, only *x*^(0)^ from Region 1 and *x*^(4)^ from Region 3 were observed, so a directed path 0 ⇝ 4 exists but not the reverse path. In Example 2, only *x*^(2)^ from Region 2 and *x*^(4)^ from Region 3 were observed; both receive input from the hidden Region 1, but neither is causally upstream of the other. All remaining components were treated as unobserved, and observation noise was added after simulation of the latent trajectory without affecting its dynamics. The NumPy random seed was set to zero.

### Time-lagged covariance regression

The time-lagged covariance criterion was evaluated in both directions using the two available observations as the common past variables. For Figs. 5B and 6B, we used *n* = 300 forward delays and *l* = 400 past delays. For a tested direction *i* ⇝ *j*, with (*i, j*) equal to (0, 4) or (4, 0) in Example 1 and (2, 4) or (4, 2) in Example 2, the past vector was 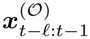 with *O* = *{i, j}*. For *s ∈ {*train, test*}*, let 𝒯_*s*_ denote the valid time indices and *T*_*s*_ := |𝒯_*s*_|. We constructed

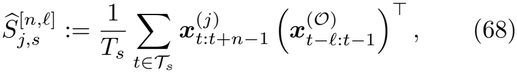

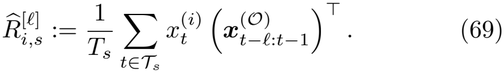

In the numerical calculations, the common normalization by the number of samples was omitted because it does not affect the regression or the correlation below.

The regression relation was fitted on the first half of the trajectory and evaluated on the second half. The regression matrix was estimated as

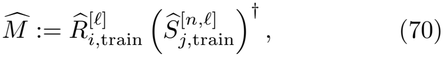

where † denotes the Moore Penrose pseudoinverse. Its generalization to the second half was quantified by

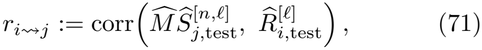

where the Pearson correlation was calculated across the entries of the two row vectors. The procedure was applied separately to 0 ⇝ 4 and 4 ⇝ 0 in Example 1, and to 2 ⇝ 4 and 4 ⇝ 2 in Example 2. The resulting correlations are shown in Figs. 5B and 6B.

### Estimation of stochastic Koopman eigenvalues

The stochastic Koopman eigenvalue inclusion criterion was evaluated using the Hankel DMD method for stochastic systems proposed in [29], with eigenvalues estimated independently from each observed component and retained according to their reproducibility across separate portions of the trajectory. For each observed component *q* ∈{0, 4} in Example 1 or *q* ∈{2, 4} in Example 2, we used *n* = 300 forward delays and *l* = 400 past delays. In this analysis, the past variables in Sec. Estimation of stochastic Koopman eigenvalues were restricted to the same observed component, corresponding to *O* = *{q}*. For valid time indices 𝒯 and *T* := |𝒯|, we constructed

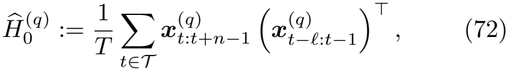

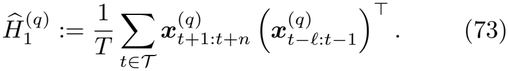

In the numerical calculations, the common normalization by the number of samples was omitted because it does not affect the retained rank or the Koopman operator estimate below. Thus, the stochastic Koopman eigenvalues associated with each component were estimated without using observations of the other component.

The dimension retained in each Hankel DMD calculation was selected from the singular values of 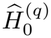. Writing

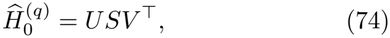

the retained rank *r* was determined using singular value hard thresholding [56]. Let *U*_*r*_, *S*_*r*_, and *V*_*r*_ denote the corresponding retained factors. The matrix representation of the stochastic Koopman operator was then estimated as

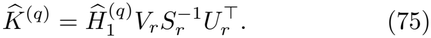

Eigenvalues that were unstable between the two halves of the trajectory were excluded from the sets of eigenvalues shown in the figures. The first and second halves were used to estimate 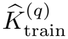 and 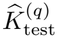, respectively. For each right eigenpair

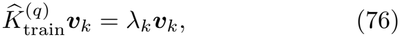

we evaluated

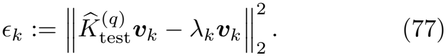

Let *ϵ*_(1)_ *≤ ϵ*_(2)_ *≤ · · ·* denote these residuals in ascending order. The cutoff index was defined by

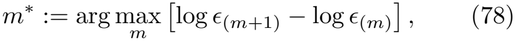

and only eigenvalues satisfying

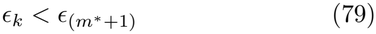

were retained. These eigenvalues are shown in Figs. 5C and 6C. The black points show the exact eigenvalues exp(*µ*_*k*_Δ*s*) of the sampled latent dynamics, where *µ*_*k*_ are the eigenvalues of the full six-dimensional drift matrix *A*. For the modal covariance reconstructions, the retained training-half eigenvalues and eigenvectors were used to reconstruct the time-lagged covariance sequence calculated independently from the test half. The modal amplitudes were obtained by projecting a single test-half covariance vector onto the retained eigenvectors using the Moore Penrose pseudoinverse, without fitting the full covariance sequence. The individual real-valued modal contributions were also calculated.

### Granger causality

Pairwise Granger causality was calculated in both directions from the same two noisy observations used by the proposed methods. For a tested direction *i → j* and lag order *p*, the restricted model contained an intercept and the previous *p* observations of *x*^(*j*)^, whereas the full model additionally contained the previous *p* observations of *x*^(*i*)^. Let RSS_restricted_ and RSS_full_ denote the residual sums of squares of the restricted and full models, respectively. The Granger causality score was

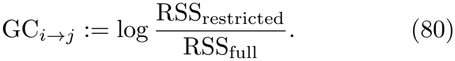

The autoregressive lag order was selected separately for each causal direction using the Bayesian information criterion [57]. We considered *p* = 1, …, 50 and calculated

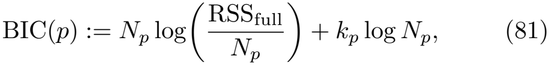

where *N*_*p*_ is the number of regression samples and *k*_*p*_ is the number of parameters in the full model for lag order *p*. The value of *p* minimizing this criterion was used to calculate the scores shown in Figs. 5D and 6D.

### Convergent cross mapping

CCM was applied to the same two noisy observed time series using `pyEDM`. For the direction *i* ⇝ *j*, the cross map skill 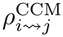 was defined as the Pearson correlation between *x*^(*i*)^ and its reconstruction from delay coordinates of *x*^(*j*)^. The embedding dimension and delay were selected from self prediction without using the causal cross map result. We considered embedding dimensions *E* ∈ {10, 20, 30, 40, 50, 60, 70, 80} and delays *τ* ∈*{−* 1, *−* 2, *−* 5, *−* 10}samples. For every pair (*E, τ*), one step self prediction with *T*_*p*_ = 1 was evaluated separately for the two observed components in each example using simplex projection. The first and second halves of the trajectory were used in a blocked two fold procedure in which they exchanged the roles of library and prediction data. A gap of 790 samples, equal to the largest candidate embedding window (*E*_max_ *−* 1) |*τ* |_max_ = 79*×* 10, was placed at the fold boundary. For each observed component, the self prediction skills from the two folds were averaged, and the mean of the resulting values for the two observed components was used as the selection score. The pair (*E, τ*) maximizing this score was selected separately for each example and used for the subsequent CCM analysis in both directions.

The convergence curves were calculated by varying the library size while keeping the selected embedding parameters fixed. We used

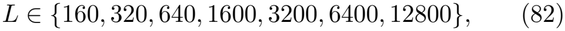

with *T*_*p*_ = 0 and exclusion radius zero. For each value of *L*, 20 randomly sampled libraries were evaluated, with the base random seed for CCM set to one. The curves in Figs. 5E and 6E show the mean cross map skill across the 20 samples, and the shaded regions show the 95% confidence intervals of those means, calculated as the sample mean plus or minus *t*_0.975,19_ times the sample standard deviation divided by 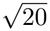. These confidence intervals quantify uncertainty due to random library sampling conditional on the simulated time series, rather than variation across independent stochastic trajectories.

### State-space modeling

N4SID and the Kalman-filter-based EM algorithm were applied to the same two noisy observed time series used by the other methods, with the latent-state dimension fixed at six. Let *s*_*q*_ denote the standard deviation of the noisy observed time series *x*^(*q*)^. Before model estimation, each observed time series was divided by its standard deviation without subtracting its mean.

We first estimated a discrete-time linear stochastic state-space model using N4SID [40], implemented in `nfoursid`, with 40 block rows. The estimated state coordinates were then transformed so that the two observations corresponded to the state components indexed by *i* and *j*, apart from observation noise. The remaining coordinates were constructed using an orthonormal basis of the null space of the estimated observation matrix.

We subsequently refined the N4SID estimate using the Kalman-filter-based EM algorithm [48]. The state transition matrix and the dynamical and observation noise covariance matrices were initialized using the corresponding N4SID estimates, while the cross covariance between dynamical and observation noise was set to zero. The initial state mean was set to zero, and the initial state covariance was set to the stationary covariance of the estimated dynamics if the estimated transition matrix was stable, and to the identity matrix otherwise. The observation matrix was kept fixed, while the state transition matrix, the two noise covariance matrices, and the initial state mean and covariance were updated by the EM algorithm. The E-step used Kalman filtering and Rauch–Tung–Striebel smoothing, and the M-step maximized the expected complete-data log likelihood. Covariance eigenvalues were floored at 10^*−*10^ to maintain positive definiteness. We allowed up to 10^5^ iterations and terminated the iteration when the change in the log likelihood of the rescaled observations satisfied

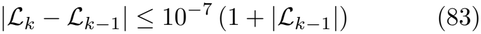

after at least five iterations, where ℒ_*k*_ denotes the log likelihood at iteration *k*. The iteration was also terminated if the log likelihood decreased beyond numerical tolerance.

To compare the estimated couplings in the two directions independently of the scales of the observed variables, we used standardized state transition coefficients. Let *Â*^N4SID^ and *Â*^EM^ denote the estimated state transition matrices expressed in the original units. For the direction *i→ j*, the standardized coefficients are defined as

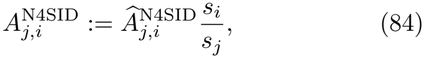

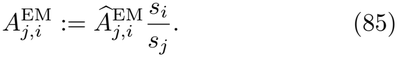

Each coefficient represents the model-implied change in state component *j* at the next time step, in units of *s*_*j*_, for an increase of *s*_*i*_ in state component *i*, holding the other current state components fixed. These coefficients are shown in Figs. 5F,G and 6F,G.

## ACKNOWLEDGMENTS

D.S. is supported by RIKEN Center for Brain Science, the Special Postdoctoral Research Program at RIKEN and JST ACT-X Grant Number JPMJAX26LE. M.O. is supported by JST Moonshot R&D Grant No. JPMJMS2012 and JSPS KAKENHI Grant-in-Aid for Transformative Research Areas Grant No. 23H04834.

## AUTHOR CONTRIBUTIONS

D.S. and M.O. designed research; D.S. and M.O. derived the theoretical results; D.S. and M.O. analyzed data; and D.S. and M.O. wrote the paper.

## Supplemental Material

### LIMITATIONS OF THE OBSERVABILITY-BASED TEST

In this section, we examine how rank deficiency of the latent trajectory matrix *X* defined in Eq. 15 can lead to false-positive causal detection in observability-based tests. We show that this limitation applies to both our regression-based test and the Hankel-rank-based test of Succar et al. [1]. We then illustrate this limitation with an explicit example involving a hidden common input.

Equation 17 clarifies a limitation of the regression-based causal criterion: If *X* is rank deficient, a nonzero row 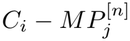 can annihilate all sampled states, and exact regression can hold even when the structural relation fails. Full row rank of *X* is a simple sufficient condition rather than a necessary one; for a particular pair, it is sufficient that the sampled states distinguish *C*_*i*_ from every row in 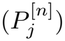.

The same limitation applies to the Hankel-rank-based test of Succar et al. [1]. Using the notation of Eq. 28, the observed Hankel matrices satisfy

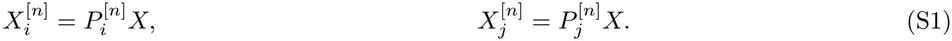

The rank condition

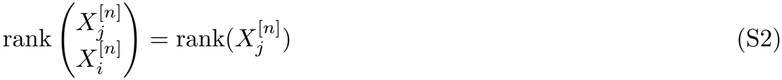

is equivalent to 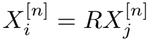 for some *R ∈* ℝ^*n×n*^. Using Eq. S1, we obtain

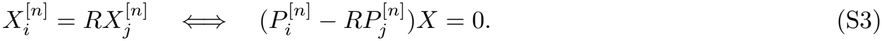

When *X* is rank deficient, this condition can hold even if 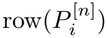 is not included in row 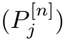. Thus, the Hankel-rank test can also give a false-positive indication of a causal pathway.

A hidden common input gives an explicit example in which insufficient trajectory rank produces reconstructability without a causal path. Consider

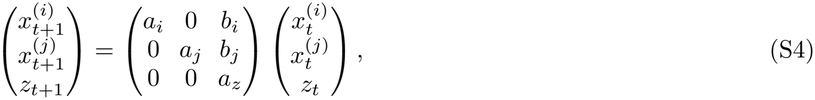

where *z* causally influences both *i* and *j*, while there is no causal path between *i* and *j*. For *a*_*z*_ *≠a*_*i*_, *a*_*j*_, define *h*_*q*_ := *b*_*q*_*/*(*a*_*z*_ *− a*_*q*_) for *q ∈ {i, j}*. The solution is

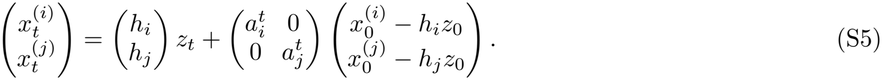

If the initial state satisfies 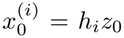 and 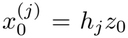, the trajectory lies exactly on the one-dimensional common mode,

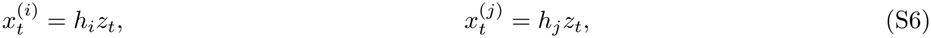

and the two observed variables reconstruct one another exactly despite the absence of either causal path. More generally, if |*a*_*i*_ |, |*a*_*j*_| *<* |*a*_*z*_| *≤* 1, the components specific to *i* and *j* decay relative to the common mode, so a sufficiently late recording satisfies

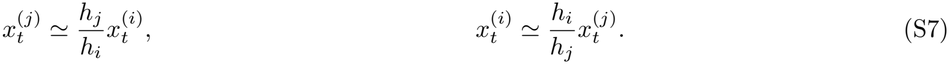

The example shows directly how an uninformative or nearly rank deficient trajectory can hide the state directions that distinguish common input from causal inclusion.

### KOOPMAN SPECTRAL INCLUSION

In this section, we derive the Koopman eigenvalue-inclusion criterion for causal pathways from the observability relation established in the main text [1, 2]. We first show that inclusion of observability row spaces is equivalent to inclusion of the Koopman Krylov spaces generated by the corresponding observations. We then show that inclusion of these spaces implies inclusion of their Koopman eigenvalues, and establish the converse when the eigenvalues of the system matrix are distinct, as holds generically under the assumed interaction structure.

#### Koopman Krylov spaces and observability

To prove the equivalence between causal pathways and Koopman eigenvalue inclusion, we first establish the correspondence between the Koopman Krylov spaces generated by individual observations and the row spaces of their observability matrices. For each observed component *q∈{i, j}*, the matrix *K*^(*q*)^ introduced in the main text represents the Koopman operator restricted to the invariant subspace spanned by successive Koopman iterates of the observation function *g*_*q*_(***x***) = *C*_*q*_***x*** [3, 4]. To establish the correspondence with observability, we show that the first *n* Koopman iterates of *g*_*q*_ are the linear functions specified by the rows of 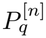. For the deterministic system in Eq. 1, with the Koopman operator defined in Eq. 20, the iterates satisfy

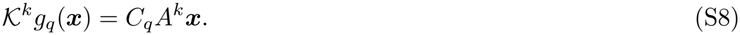

We denote by 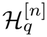 the Koopman Krylov space spanned by the first *n* iterates of *g*_*q*_:

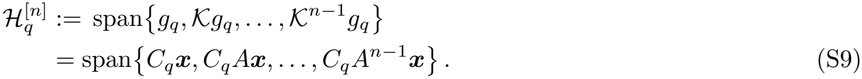

Since 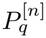 has rows *C*_*q*_, *C*_*q*_*A*, …, *C*_*q*_*A*^*n−*1^, Eq. S9 implies

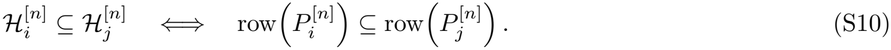

Thus, the inclusion relation between observability row spaces can equivalently be expressed in terms of the Koopman Krylov spaces generated by the corresponding observations.

Using the correspondence established above, we can express the observability criterion for causal pathways as inclusion of Koopman Krylov spaces for sufficiently many delays. To do so, we show that 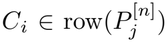 is equivalent to 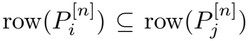. By the Cayley–Hamilton theorem, when *n ≥ d*, 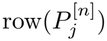 is invariant under right multiplication by *A*. If 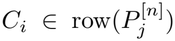, this invariance implies 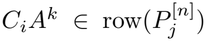 for every *k ≥* 0, and hence 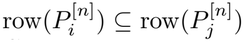. Conversely, inclusion of these row spaces implies 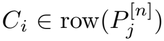 because *C*_*i*_ is a row of 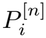. Combining this with the generic correspondence in Eq. 11 and the function-space correspondence in Eq. S10 yields

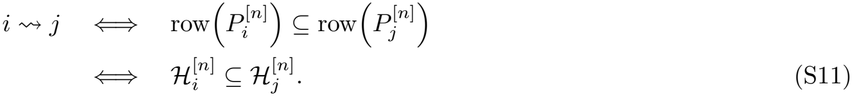

To relate the causal-path criterion in Eq. S11 to the eigenvalues of *K*^(*q*)^, we show that the finite Koopman Krylov spaces coincide with the invariant subspaces used to define these matrices. We define the space generated by all Koopman iterates of *g*_*q*_ as

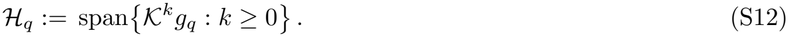

By construction, *H*_*q*_ is the smallest 𝒦-invariant subspace containing *g*_*q*_. For linear observations, *H*_*q*_ is finite-dimensional and equals 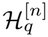 for *n ≥ d* by the Cayley–Hamilton theorem. For the spectral analysis below, these function spaces are complexified when necessary. We denote the restriction of the Koopman operator to this space by 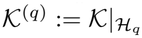, which acts as

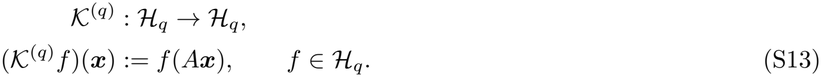

Its matrix representation is denoted by *K*^(*q*)^, as in the main text. Consequently, Eq. S11 gives *i* ⇝ *j⇔H* _*i*_ *⊆ H*_*j*_ under the same generic conditions.

#### Proof of Koopman eigenvalue inclusion

Building on the correspondence between causal pathways and invariant-space inclusion established above, we now prove the generic equivalence between causal pathways and eigenvalue inclusion for *K*^(*i*)^ and *K*^(*j*)^. Under the assumed interaction structure with independently variable nonzero diagonal entries, *A* generically has distinct eigenvalues, a condition needed for the converse implication.

We first prove that the existence of a causal pathway *i* ⇝ *j* implies eigenvalue inclusion. If *H*_*i*_ *⊆ H*_*j*_ and *ϕ ∈ H*_*i*_ is an eigenfunction of the restricted Koopman operator 𝒦^(*i*)^ with eigenvalue *λ*, then *ϕ ∈ H*_*j*_ and 𝒦^(*j*)^*ϕ* = 𝒦^(*i*)^*ϕ* = *λϕ*. Since *K*^(*q*)^ is a matrix representation of 𝒦^(*q*)^, this implies

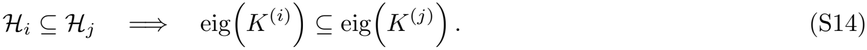

Together with Eq. S11, this gives

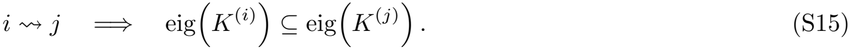

We next prove the converse implication: eigenvalue inclusion implies the existence of a causal pathway *i* ⇝ *j* when *A* has distinct eigenvalues. Denote these eigenvalues by *λ*_1_, …, *λ*_*d*_, and let 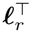 be a corresponding nonzero left eigenvector satisfying 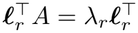 for each *r* = 1, …, *d*. Since the left eigenvectors form a basis of ℂ^*d*^, the functions 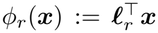 form a basis of the space of linear observables and satisfy 𝒦*ϕ*_*r*_ = *λ*_*r*_*ϕ*_*r*_. We can therefore expand the observation function as 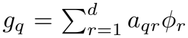, where *a*_*qr*_ *∈* ℂ are the expansion coefficients. Applying the Koopman operator repeatedly gives 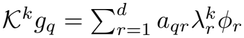. Since *H*_*q*_ is generated by these iterates, we have

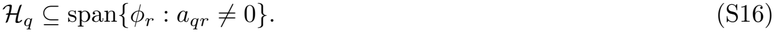

To show the reverse inclusion, we write the first *d* iterates as

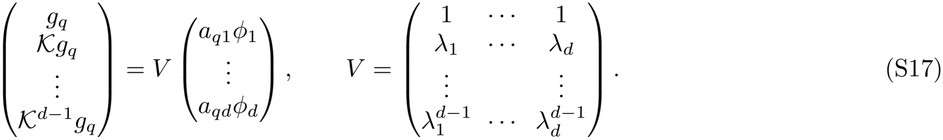

Since the eigenvalues are distinct, the Vandermonde matrix *V* is invertible. Multiplying by *V* ^*−*1^ shows that each *a*_*qr*_*ϕ*_*r*_ is a linear combination of the Koopman iterates of *g*_*q*_ and hence belongs to *H*_*q*_. Therefore, *ϕ*_*r*_ *∈ H*_*q*_ whenever *a*_*qr*_*≠* 0, giving

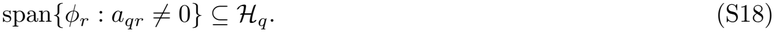

Combining the two inclusions yields *H*_*q*_ = span*{ϕ*_*r*_ : *a*_*qr*_ *≠*0*}*. Since these eigenfunctions form a basis of *H*_*q*_ and satisfy *K*^(*q*)^*ϕ*_*r*_ = *λ*_*r*_*ϕ*_*r*_, the eigenvalues of *K*^(*q*)^ are exactly *{λ*_*r*_ : *a*_*qr*_*≠* 0*}*. Thus,

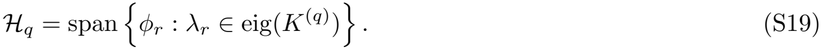

Now suppose that eig(*K*^(*i*)^) *⊆* eig(*K*^(*j*)^). The preceding equality implies that every eigenfunction spanning *H*_*i*_ also belongs to *H*_*j*_, and therefore

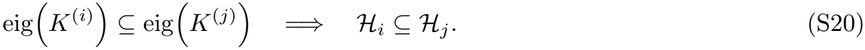

Combining this with the generic observability correspondence in Eq. S11 proves the equivalence in Eq. 27 of the main text.

### WHY A FINITE-DIMENSIONAL LINEAR DETERMINISTIC AUGMENTATION DOES NOT RESTORE FINITE DELAY RECONSTRUCTION

Having shown in the main text that stochastic noise prevents the direct application of the deterministic reconstruction-based causal criterion [1, 2], we now show that treating a stochastic system as a higher-dimensional linear deterministic system with many additional hidden variables does not resolve this difficulty. One might expect that a stochastic system could be represented as a sufficiently high-dimensional deterministic system. However, reproducing independent dynamical noise in this way requires an increasing number of hidden-state dimensions, and when such noise enters the downstream component, the number of downstream delays required to reconstruct the upstream variable also diverges.

A linear deterministic augmentation attempts to reproduce dynamical noise by replacing it with the contribution of additional hidden variables. For the stochastic system ***x***_*t*+1_ = *A****x***_*t*_ + ***ξ***_*t*_ introduced in the main text, where ***x***_*t*_ *∈* ℝ^*d*^ and *A ∈* ℝ^*d×d*^, consider

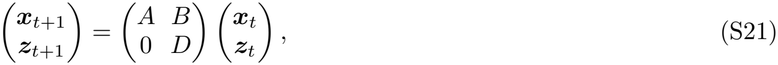

where 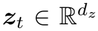 is the additional hidden state and *d*_*z*_ is its dimension. The matrix 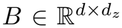 determines how the hidden state affects ***x***_*t*_, while 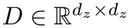 determines the dynamics of the hidden state.

#### Hidden-state dimension required for deterministic representation

Exactly reproducing independent dynamical noise over *T* consecutive time steps requires the dimension *d*_*z*_ to increase with *T*. An exact representation must reproduce the joint distribution of the original noise sequence 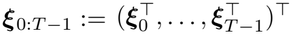, and hence its covariance matrix. We therefore compare the rank of Cov(***ξ***_0:*T −*1_) with that of the corresponding sequence generated by the deterministic hidden variables. Since ***z***_*t*_ = *D^t^* ***z***_0_, the latter sequence is

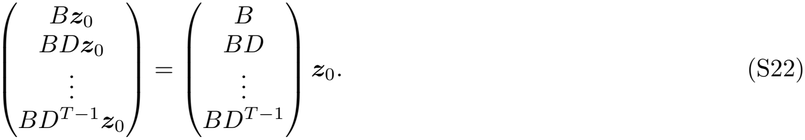

The covariance matrix of this vector has rank at most *d*_*z*_, since it is a linear function of the *d*_*z*_-dimensional initial state ***z***_0_. For the original stochastic system, let Σ_*ξ*_ := Cov(***ξ***_*t*_) and *r*_*ξ*_ := rank(Σ_*ξ*_). Since the dynamical noise is independent across time, Cov(***ξ***_0:*T −*1_) has rank *Tr*_*ξ*_, in contrast to the upper bound *d*_*z*_ for the deterministic representation. Matching the two covariance matrices therefore requires

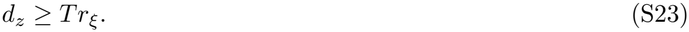

Thus, no fixed finite-dimensional linear deterministic augmentation can reproduce independent dynamical noise over arbitrarily many time steps *T* when *r*_*ξ*_ *>* 0.

#### Delay length required for upstream reconstruction

Even when a directed causal path *i* ⇝ *j* exists, the number of downstream delays required to reconstruct the upstream variable in an exact deterministic augmentation diverges as *T → ∞* if dynamical noise enters the downstream component. Although *n* scalar delay observations can span at most *n* independent linear functions of the augmented state, this dimension bound alone does not determine whether the upstream variable can be reconstructed. We therefore examine the observability condition for the upstream variable directly. For the augmented deterministic system, define

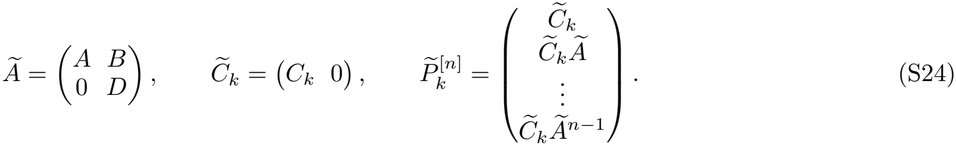

Reconstructing the upstream variable from *n* downstream delays requires 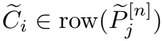.

Each successive downstream observation introduces a new linearly independent dependence on the initial hidden state ***z***_0_ when the augmentation exactly reproduces independent dynamical noise entering the downstream component. Specifically, suppose the dynamical noise in the *j*th component is nonzero, i.e., 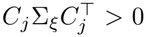. For the deterministic augmentation to reproduce *T* independent noise terms exactly, *C*_*j*_*BD*^*s*^ cannot be a linear combination of the rows of *B*, …, *BD*^*s−*1^ for *s* = 1, …, *T −* 1, and *C*_*j*_*B* must be nonzero. Otherwise, the contribution to the *j*th component at time *s* would be determined by the noise at preceding times, contradicting the joint distribution that the augmentation must reproduce. For 1 *≤ t ≤ T*, the downstream component of the augmented state is

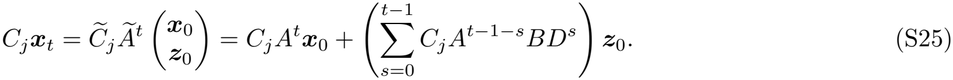

The row vector multiplying ***z***_0_ contains the term *C*_*j*_*BD*^*t−*1^, whereas all its other terms involve only *B*, …, *BD*^*t−*2^. For *t* = 1, this row vector is *C*_*j*_*B* ≠ 0. For *t ≥* 2, the term *C*_*j*_*BD*^*t−*1^ cannot be expressed as a linear combination of the rows of *B*, …, *BD*^*t−*2^, which also determine the dependence of all preceding downstream observations on ***z***_0_. Consequently, the row vectors multiplying ***z***_0_ in the downstream observations at times 1, …, *T* are linearly independent.

This linear independence prevents 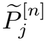 from spanning 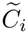 for *n ≤ T* + 1. Since the row vectors multiplying ***z***_0_ in the downstream observations at times 1, …, *n −* 1 are linearly independent, no nontrivial linear combination of these observations can eliminate their dependence on ***z***_0_. Therefore, any linear combination of the rows of 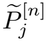 that has no dependence on ***z***_0_ must use only its first row 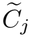. Since 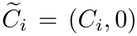 also has no dependence on ***z***_0_ but is not proportional to 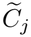 for distinct components *i* and *j*, we obtain

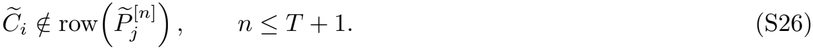

Thus, the minimum number of downstream delays *n*_min_ required for upstream reconstruction satisfies

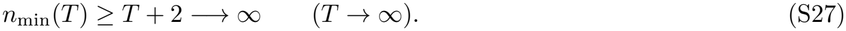

Therefore, reproducing arbitrarily long sequences of independent dynamical noise through additional deterministic hidden variables requires not only an unbounded hidden-state dimension but also an unbounded number of downstream delays for upstream reconstruction when dynamical noise enters the downstream component. Hence, representing stochastic dynamics as a higher-dimensional linear deterministic system does not restore the finite-delay reconstruction criterion used in the main text.

### COORDINATE INVARIANCE OF OBSERVABILITY DESPITE COORDINATE DEPENDENCE OF THE STATE TRANSITION MATRIX

In this section, we provide a detailed explanation of the coordinate invariance of observability, which was discussed in the main text as an advantage of observability-based causal inference over identifying causal pathways directly from an estimated state transition matrix. To clarify the importance of this invariance, we first examine causal inference based on state-space modeling, which is widely used to infer neural interactions from partial observations. We show that different choices of hidden-state coordinates can yield the same observation likelihood but different causal pathways, making direct inference from an estimated state transition matrix potentially misleading [5, 6]. We then derive the invariance of the observability relation and explain why the transformed model does not contradict the generic correspondence between causal pathways and observability.

We first consider a linear stochastic system with no causal pathway 1 ⇝ 2 between its observed components. The system is given by

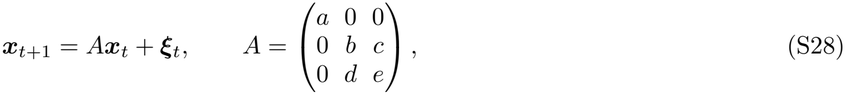

where 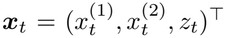, the first two components are observed, and *z*_*t*_ is hidden. The observation matrices are *C*_1_ = (1, 0, 0) and *C*_2_ = (0, 1, 0), so that 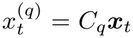 for *q* = 1, 2. Assume *a, b, c, d, e* ≠ 0 and choose the parameters such that the system is stable. The first component is dynamically isolated from the other two, so there is no directed path from component 1 to component 2.

A change of hidden-state coordinates can introduce a directed connection between the observed components without changing the observed variables. Specifically, let

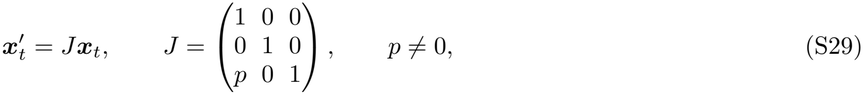

which leaves the observed variables unchanged and replaces the hidden state by 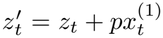. In the transformed coordinates, the system becomes

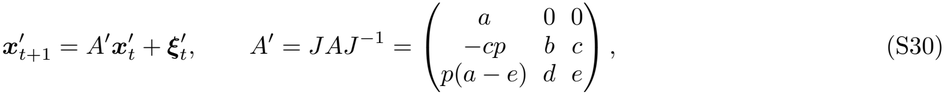

where 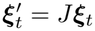. In particular, 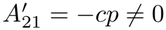, so the transformed state transition matrix contains a direct connection from component 1 to component 2, even though the original matrix does not.

Despite this difference in causal pathways, the two models have the same observation likelihood. For Gaussian dynamical noise with covariance Σ_*ξ*_, the transformed noise has covariance *J*Σ_*ξ*_*J*^⊤^, and the initial-state distribution is transformed by the same change of coordinates. For an observation matrix *C*_*q*_, the corresponding matrix in the transformed system is 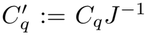. Because the transformation leaves both observed components unchanged, 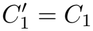 and 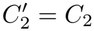 in this example. Consequently, the two models generate identical distributions for every finite sequence of observed data and hence have the same likelihood. Thus, likelihood maximization based on the observed time series alone cannot distinguish the two models.

In contrast, the observability-based criterion avoids falsely detecting a causal pathway introduced by a change of hidden-state coordinates, because the observability relation remains invariant under such transformations. For any observation *q* and delay length *n*, the transformed observability matrix satisfies

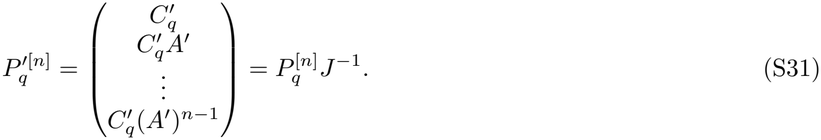

Since *J* is invertible, it follows that

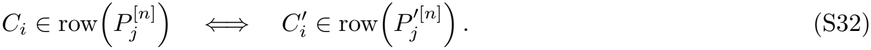

For the original system in Eq. S28, 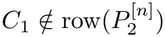 for any *n*, because every row *C*_2_*A*^*k*^ of the observability matrix has zero first component. Equation S32 therefore implies that 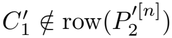, even though 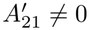.

The transformed model does not contradict the generic correspondence between causal pathways and observability [1, 2]. At first glance, the example appears inconsistent with this correspondence: although 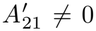 implies a directed path 1 ⇝ 2, the observability inclusion 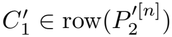 does not hold for any *n*. This apparent contradiction is resolved by the genericity assumption, which excludes exceptional parameter configurations of measure zero for a fixed network structure. Specifically, the coefficients of the transformed matrix satisfy the exact relation

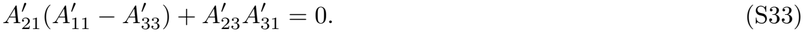

This relation produces a cancellation between the direct and indirect dynamical contributions of the first component to the second. Within the space of matrices whose nonzero entries can vary independently under the transformed graph structure, Eq. S33 defines a nongeneric subset. The transformed model therefore has a directed pathway but does not satisfy the corresponding observability inclusion because its parameters obey this special algebraic constraint. Importantly, the constraint holds under the coordinate transformation even when the original parameters and the transformation parameter *p* are chosen generically. Thus, genericity within a fixed network structure is different from genericity under changes of hidden-state coordinates.

The coordinate invariance of observability provides an advantage over identifying causal pathways directly from the state transition matrix of an estimated state-space model. Different models can have the same observation likelihood but different causal pathways, whereas the observability relations underlying our criteria remain unchanged under transformations of hidden-state coordinates. These observability relations can therefore be evaluated from state-space representations related by an invertible coordinate transformation without uniquely determining the hidden-state coordinates, while their interpretation as causal pathways relies on the genericity assumption for the underlying network structure.

